# A Tunable Centromere-inheritance Switch Links DNA Replication to Germline Regeneration and Reproductive Aging

**DOI:** 10.64898/2026.11.25.769226

**Authors:** Rajesh Ranjan, Hao-Yu S Huang, Monica Perumattam, Xin Chen

## Abstract

Centromeres direct chromosome segregation and are defined not by DNA sequence but by CENP-A-containing chromatin, raising the question of how centromeric identity is faithfully transmitted through DNA replication, and whether this process influences stem cell behavior. In the *Drosophila* male germline, germline stem cells (GSCs) assemble asymmetric sister centromeres linked to non-random sister-chromatid segregation, but how this asymmetry is established and whether it contributes to germline function remain unclear. Using high-resolution microscopy on cell-type and stage-specific chromatin fibers, we show that pre-existing CENP-A (CID in flies) is recycled asymmetrically onto newly replicated sister centromeres in early germ cells including GSCs, while differentiating progenitors redistribute CID nearly symmetrically. Inner kinetochore component CENP-C shows a similar pattern, with both proteins enriched on the lagging strand. The CID chaperone CAL1 associates with centromeres during S phase and is required for this asymmetric incorporation of both CID and CENP-C and for normal germline function; compromising CAL1 leads to either early-germline tumors or germ cell loss. Intriguingly, reducing lagging-strand Primase 1, a component of the DNA polymerase α (Polα) complex, is sufficient to induce sister centromere asymmetry in differentiating progenitors, promoting a stem cell-like centromere state, proper centrosome orientation, and niche-directed microtubule behavior during dedifferentiation of progenitors. Combining modest CID overexpression with Primase 1 reduction further enhances dedifferentiation and redifferentiation, significantly improving male fertility during aging and regeneration following γ-irradiation. Together, these findings identify that replication-coupled, strand-biased centromere inheritance can be tuned to regulate cellular plasticity, linking DNA replication to regenerative capacity and reproductive fitness.

## Introduction

Adult stem cells must preserve their long-term identity while continuously generating differentiating progeny. This balance depends on the faithful inheritance of both genetic and epigenetic information through repeated cycles of DNA replication and cell division. During S phase, nucleosomes are disrupted ahead of the replication fork, parental histones are recycled onto nascent DNA, and newly synthesized histones are incorporated to complete chromatin maturation^1–6^. Although this process is generally viewed as a mechanism for faithfully propagating chromatin states, replication-dependent nucleosome assembly also provides an opportunity to remodel the epigenome. Consequently, replication-coupled histone inheritance may generate distinct epigenetic states on genetically identical sister chromatids when parental histone recycling is spatially, temporally, or strand-specifically biased^7,8^.

Centromeres provide an ideal chromatin system to test this idea. In most eukaryotes, centromere identity is specified not by conserved DNA sequences but by nucleosomes containing the histone H3 variant CENP-A (Centromere Identifier, CID, in *Drosophila*)^9–11^. CID-containing nucleosomes recruit inner kinetochore proteins, including CENP-C, thereby establishing the platform for kinetochore assembly and chromosome attachment to spindle microtubules in mitosis^9,11^. During DNA replication, pre-existing CID is recycled onto nascent centromeres, whereas newly synthesized CID is deposited at centromeres during the cell cycle in a manner that varies among cell types and species^12–15^. Thus, centromere inheritance provides both an essential mechanism for genome stability and an experimentally tractable model for understanding epigenetic inheritance.

The *Drosophila* male germline provides a powerful *in vivo* system for investigating how centromere inheritance is regulated during development^16–19^. Germline stem cells (GSCs) reside adjacent to the niche and divide asymmetrically to produce one self-renewed stem cell and one differentiating gonialblast (GB)^16–18^. Previous studies demonstrated that male GSCs establish asymmetric sister centromeres and sister kinetochores, which coordinate with temporally asymmetric microtubule dynamics to ensure non-random sister-chromatid segregation^19–23^. These findings indicate that sister chromatids acquire distinct centromeric states before mitosis, yet the molecular mechanisms that establish this asymmetry remain unknown.

A plausible stage for establishing sister centromere asymmetry is DNA replication, which is itself an asymmetric process. Leading-strand synthesis is continuous, whereas lagging-strand synthesis requires repeated priming by RNA Primase-DNA polymerase α (Polα) complex, Okazaki-fragment synthesis, and ligation^4,5^. Recent studies have shown that replisome components and strand-specific DNA polymerases regulate the transfer of parental histones to leading and lagging strands^4,5,24,25^, respectively. In particular, modest reduction of lagging-strand Polα leads to transient leading– and lagging-strand synthesis asynchrony that biases parental histone recycling toward the leading strand^26^. Whether such a replication-coupled mechanism contributes to asymmetric CID inheritance in stem cells, however, remains unknown.

If sister centromere asymmetry is established during DNA replication, factors that maintain centromere identity may contribute to this process. In *Drosophila*, the CID chaperone CAL1 (Chromosome Alignment Defect 1) interacts with both CID and CENP-C and is essential for centromere maintenance^27–29^. Although CAL1 is required for incorporating new CID^27,28^, whether it also participates in recycling parental CID during DNA replication is unknown. Addressing this question is particularly important in stem cells, where asymmetric sister centromeres have been implicated in chromosome behavior, cell fate determination, tissue homeostasis, and regeneration^19,23,30^.

Here we show that replication-dependent, strand-biased CID inheritance establishes sister centromere asymmetry in the *Drosophila* male germline. Super-resolution imaging of newly replicated chromatin fibers reveals asymmetric recycling of parental CID in GSCs, but not in differentiating spermatogonia cells (SGs), a process coordinated by CENP-C and dependent on CAL1. We further show that modest reduction of Polα is sufficient to induce stem cell-like centromere asymmetry, centrosome reorientation, and polarized microtubule behavior during spermatogonial dedifferentiation. Modest CID overexpression similarly expands centromere size in differentiating SGs and, together with Polα reduction, synergistically enhances germline dedifferentiation, redifferentiation, and fertility during aging, as well as regeneration following γ-irradiation. Together, these findings establish replication-coupled centromere inheritance as a developmentally regulated epigenetic mechanism linking S phase chromatin dynamics to stem cell plasticity and reproductive fitness.

## Results

### Parental CID is asymmetrically recycled onto newly replicated sister centromeres

To determine when sister centromere asymmetry is established (Fig. 1a), we visualized centromeric chromatin immediately after DNA replication. Newly replicated chromatin fibers were isolated from early *Drosophila* male germ cells (Fig. S1), and imaged by Stimulated Emission Depletion (STED) super-resolution microscopy^3, 42^. On newly replicated sister centromeric fibers, parental CID was distributed unequally, with one sister fiber retaining substantially more CID than the other (Fig. 1b). Quantification revealed an average approximately 1.91-fold asymmetry between sister centromeres (Fig. 1c), indicating that parental CID inheritance is already biased immediately after DNA replication (Fig. 1d).

**Figure 1:**
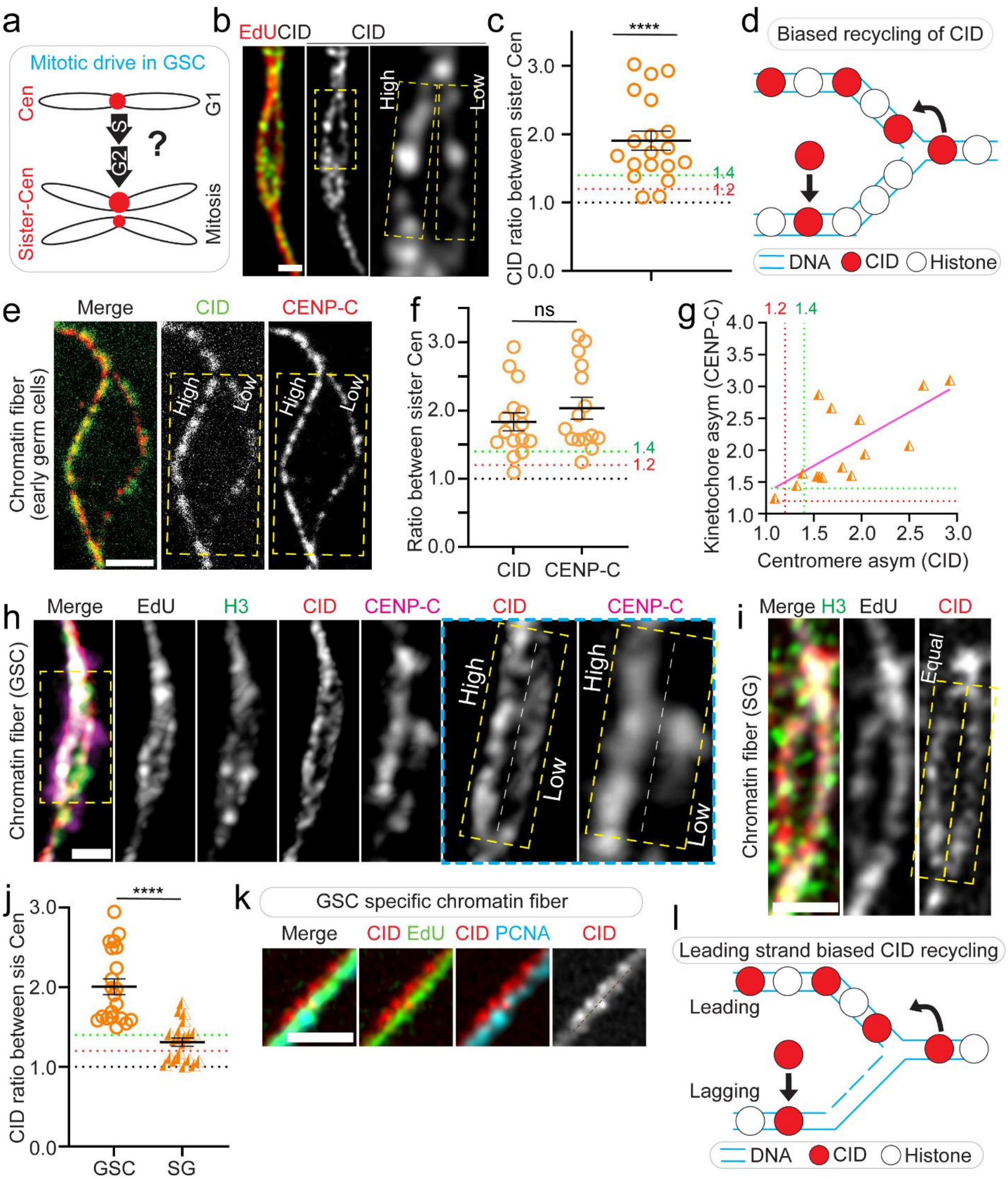
Replication-coupled asymmetric recycling of parental CID establishes sister centromere asymmetry in Drosophila male germline stem cells. **a**, Schematic illustrating asymmetric sister centromere behavior during mitotic drive/non-random sister-chromatid segregation in male germline stem cells (GSCs). **b**, Representative STED super-resolution image of an early germ cell chromatin fiber showing newly replicated sister centromeres. Pre-existing CID is asymmetrically recycled between sister centromere fibers after replication. **c**, Quantification of CID asymmetry on newly replicated sister centromere fibers. CID shows an average asymmetry of approximately 1.91±0.14-fold (n=19) between sister centromeres (Table S1). **d**, Model showing biased recycling of pre-existing CID toward one newly replicated sister chromatid. **e**, Representative STED image of an early germ cell chromatin fiber showing that newly replicated sister centromeres establish asymmetric enrichment of both CID and CENP-C on the same sister centromere. **f**, Quantification of CID and CENP-C asymmetry on newly replicated sister centromere fibers. CID shows approximately 1.83±0.13-fold (n=15) asymmetry, whereas CENP-C shows approximately 2.03±0.16-fold (n=15) asymmetry (Table S2). **g**, Two-dimensional correlation plot comparing CID and CENP-C asymmetry on newly replicated sister centromere fibers. CID and CENP-C intensities show a linear correlation (magenta line), indicating coordinated inheritance of centromeric chromatin and inner kinetochore components. [(Pearson correlation coefficient, r = 0.697) (Table S2)]. **h**, Representative GSC-specific chromatin fiber showing newly replicated sister centromeres. Pre-existing CID/CID is asymmetrically recycled in GSCs and is accompanied by asymmetric CENP-C enrichment. H3-GFP marks GSC-derived chromatin fibers, and EdU marks newly replicated DNA. **i**, Representative spermatogonial progenitor cell (SG)-specific chromatin fiber showing newly replicated sister centromeres. In contrast to GSCs, SGs show near-symmetric recycling of pre-existing CID between sister centromeres. H3-GFP marks cell-type-specific chromatin fibers, and EdU marks newly replicated DNA. **j**, Quantification of CID asymmetry on newly replicated sister centromere fibers from GSCs and SGs. GSCs show strong CID asymmetry of approximately 2.01±0.10-fold (n=21), whereas SGs show reduced asymmetry of approximately 1.31±0.05-fold (n=21). (Table S3). **k**, Representative GSC-specific chromatin fiber showing strand-biased recycling of pre-existing CID on newly replicated sister centromeres. CID is preferentially enriched on the sister fiber with lower PCNA signal, consistent with biased recycling toward the leading-strand sister centromere. PCNA marks lagging-strand-associated replication, and EdU marks newly replicated DNA. **l**, Working model showing preferential recycling of pre-existing CID toward the leading-strand sister centromere, generating replication-coupled sister centromere asymmetry in GSCs. Statistical analysis was done using unpaired t test: P<10^-4^ (****), and P>0.05 (ns). Data are presented as mean ± s.e.m. Each dot represents one newly replicated sister centromere pair. Scale bar = 500nm.

We next asked whether asymmetric parental CID inheritance is accompanied by unequal kinetochore assembly. Immunostaining revealed that the CID-high sister fiber was likewise enriched for the inner kinetochore component CENP-C (Fig. 1e). Simultaneous quantification showed an average of approximately 1.83-fold difference in CID and 2.03-fold difference in CENP-C intensity between sister fibers (Fig. 1f), and CID and CENP-C asymmetries were strongly correlated across individual sister fibers, [Pearson correlation coefficient (r=0.697), Fig. 1g]. Thus, asymmetric recycling of parental CID is accompanied by asymmetric CENP-C enrichment immediately following DNA replication, linking differential CID inheritance to the establishment of distinct inner kinetochore states.

### Centromere-inheritance asymmetry is cell-type-specific and strongest in GSCs

We next asked whether replication-coupled CID asymmetry is a general feature of germ cells or is specifically associated with the stem cell state. To address this question, we developed a cell-type– and stage-specific chromatin-fiber approach. Fluorescently tagged histones were expressed in defined germline populations, and single-molecule chromatin fibers were prepared from GSC-enriched and SG-specific populations. Newly replicated sister centromeres from GSC-enriched population exhibited robustly asymmetric CID distribution (Fig. 1h), closely matching the asymmetry observed in bulk early germ cell preparations (Fig. 1b, c). In contrast, newly replicated sister centromeres from differentiating SGs displayed substantially more symmetric CID distribution (Fig. 1i). Quantification revealed an average approximately 2.01-fold asymmetry between sister CID in GSCs, compared with only 1.31-fold in SGs (Fig. 1j).

These findings demonstrate that replication-coupled CID inheritance is developmentally regulated. Robust sister centromere asymmetry is a feature of GSCs but is largely diminished upon differentiation, suggesting that the stem cell state is associated with specialized mechanisms that couple DNA replication to asymmetric centromere inheritance.

### Parental CID recycling is biased relative to lagging-strand replication

Because sister chromatids are synthesized through distinct leading– and lagging-strand mechanisms, we next asked whether asymmetric CID recycling is associated with replication-strand identity. We used PCNA (Proliferating Cell Nuclear Antigen) enrichment as a proxy for lagging-strand-associated DNA replication on newly replicated chromatin fibers^3,24^. PCNA preferentially localized to the CID-low sister fiber, whereas the CID-high sister fiber showed reduced PCNA signal (Fig. 1k). Thus, parental CID recycling was inversely associated with PCNA enrichment, consistent with preferential recycling of parental CID onto the leading-strand sister centromere (Fig. 1l).

Together, these findings link sister centromere asymmetry to the intrinsic asymmetry of DNA replication. Rather than being distributed equally between nascent sister chromatids, parental CID is preferentially retained on one sister during replication, providing a potential mechanism through which DNA replication can generate epigenetic differences between genetically identical sister chromatids.

### CAL1 associates with replicating centromeres and is required for asymmetric CID and CENP-C inheritance

CAL1 is the dedicated CID chaperone in *Drosophila*, but whether it also acts during S phase to regulate parental CID recycling has remained unclear^27,28^. We found that CAL1 localized to centromeres during S phase (Fig. 2a) and was asymmetrically distributed between newly replicated sister centromere fibers (Fig. 2b). Quantification revealed an average approximately 1.65-fold asymmetry in CAL1 distribution between sister centromeres in early-stage germ cells (Fig. 2c). Thus, CAL1 is present at replicating centromeres and exhibits an asymmetric distribution similar to that of parental CID, consistent with a role in replication-coupled centromere inheritance.

**Figure 2:**
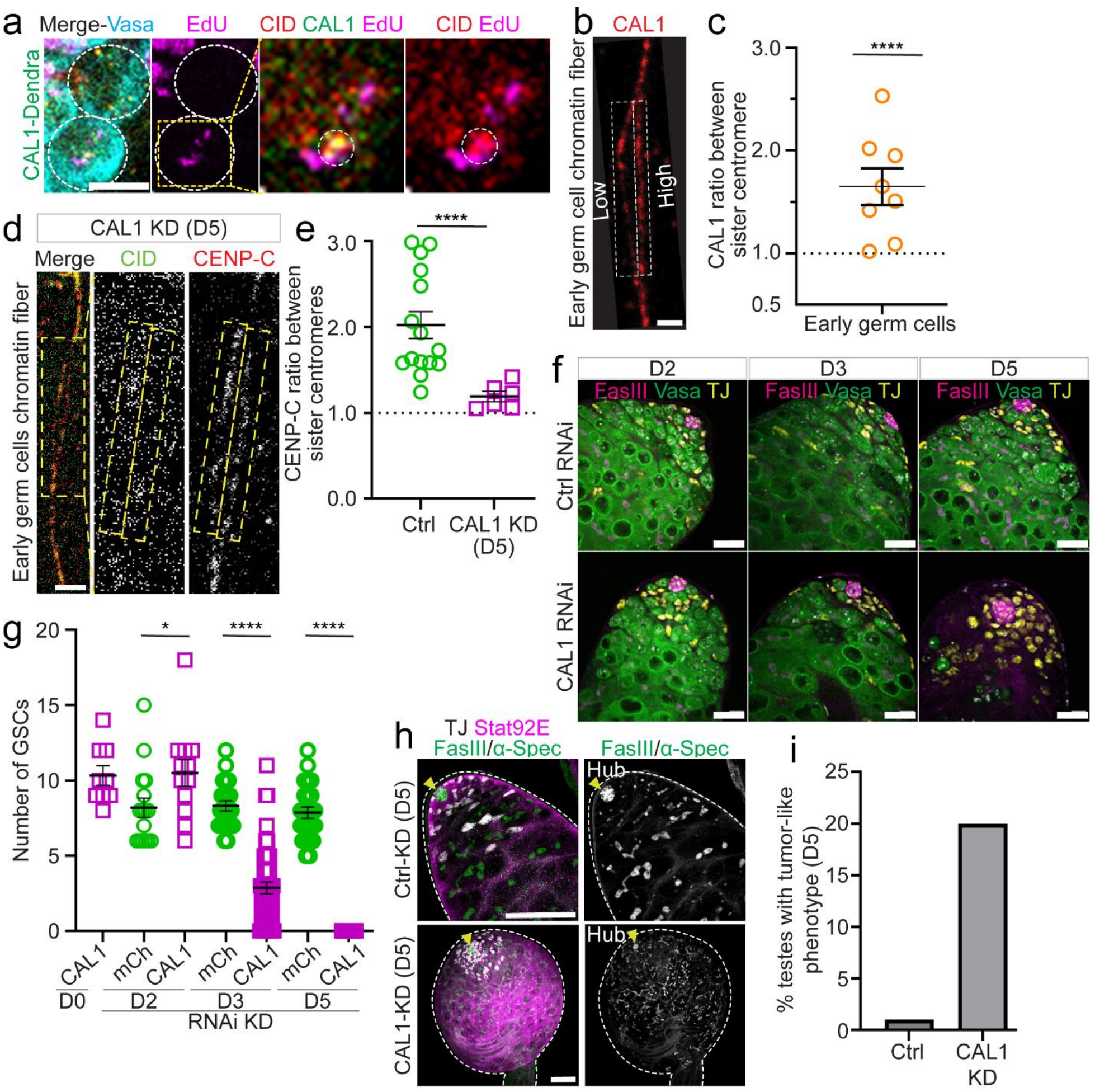
CAL1 associates asymmetrically with newly replicated centromeres and is required for CID and CENP-C asymmetry and germline maintenance. **a**, Representative image of an S phase germ cell showing colocalization of CID, CAL1 and EdU at replicating centromeres. The dotted circle marks a representative replicating centromere where CID, CAL1 and EdU signals overlap. b, Representative STED super-resolution image of a chromatin fiber from early germ cells showing newly replicated sister centromeres. CAL1 localizes asymmetrically between sister centromere fibers after replication. **c,** Quantification of CAL1 asymmetry on newly replicated centromere fibers from early germ cells. CAL1 shows an average asymmetry of approximately 1.65±0.18-fold (n=8) between sister centromeres (Table S4). **d,** Representative STED super-resolution chromatin fiber from CAL1-RNAi early germ cells showing loss of asymmetric CID and CENP-C enrichment on newly replicated sister centromeres. **e,** Quantification of CENP-C asymmetry on newly replicated centromere fibers in control mCherry-RNAi and CAL1-RNAi early germ cells. CAL1 depletion reduces CENP-C asymmetry to near-symmetric levels, approximately 1.19±0.06-fold (n=6), compared with approximately 2.02±0.16-fold (n=15) in control (Table S5). **f,** Representative immunofluorescence images of testes from control (mCherry-RNAi) and CAL1-RNAi males at days 2, 3 and 5 after RNAi induction. Testes were stained for FasIII (magenta, mark the hub), Vasa (green, mark germ cells) and Traffic jam [(TJ) (yellow, mark somatic cells)]. **g,** Quantification of GSC number in control mCherry-RNAi and CAL1-RNAi testes at days 0, 2, 3 and 5 after RNAi induction. CAL1-RNAi testes show progressive GSC loss over time, with GSC number decreasing from approximately 10 at day 0 to 0 at day 5 [D0=10.33 (n=9), D2=10.5 (n=12), D3=2.87 (n=45), and D5=0 (n=28)]. Control testes maintain GSCs over the same period, with approximately 8.19 GSCs at D2 (n=16), 8.32 at D3 (n=22) and 7.88 at D5 (n=24). (Table S6). **h,** Representative immunofluorescence images showing tumor-like germ cell accumulation in CAL1-RNAi testes at day 5 compared with control mCherry-RNAi testes. Testes were stained for FasIII (green, mark the hub), STAT92E (magenta, mark germline stem cells), TJ (white, mark somatic cells) and α-spectrin (white, mark spectrosomes and fusomes). **i,** Quantification of the percentage of testes displaying a tumor-like phenotype at day 5 in control mCherry-RNAi and CAL1-RNAi animals. Approximately 20% of CAL1-RNAi testes showed tumor-like germ cell accumulation, whereas this phenotype was rarely observed in controls. Data are presented as mean ± s.e.m. unless otherwise indicated. Statistical analysis was done using unpaired t test: P<10^-4^ (****), and P>0.01 (*). Data are presented as mean ± s.e.m. Each dot represents one newly replicated sister centromere pair or one testis, as appropriate. Scale bar = 5μm (a), 500nm (b, d), 10μm (f), 50μm (h).

To determine whether CAL1 is required for sister centromere asymmetry, we compromised CAL1 in the adult germline using a temperature-sensitive switch combined with germ cell-specific knockdown (*nanos*-GAL4; Gal80^ts^ > CAL1 RNAi) (Fig. S2a). As expected, CAL1 downregulation reduced total centromeric CID levels, consistent with previous reports^27,28^. Importantly, knocking down CAL1 also abolished asymmetric centromere inheritance: newly replicated sister centromeres in CAL1-knockdown GSCs exhibited nearly symmetric distributions of both CID and CENP-C (Fig. 2d). Quantification revealed that CENP-C asymmetry decreased from 2.02-fold in controls to 1.19-fold following CAL1 knockdown (Fig. 2e). These findings demonstrate that CAL1 is required for the asymmetric distribution of CID and CENP-C between newly replicated sister centromeres (Fig. S2b), in addition to its established role in maintaining centromere identity.

Because CAL1 knockdown disrupted asymmetric centromere inheritance, we next examined whether downregulation of CAL1 affects germline homeostasis. CAL1 knockdown led to a progressive loss of GSCs (Fig. 2f-g) and induced tumor-like accumulation of early germ cells in ∼20% of testes (Fig. 2h-i). Together, these phenotypes indicate that CAL1-dependent centromere function is important for maintaining GSCs and supporting orderly germline differentiation (Fig. S2c).

### Reducing lagging-strand Polα complex component is sufficient to induce stem cell-like centromere asymmetry in progenitors

The strand bias in parental CID recycling prompted us to ask whether lagging-strand synthesis differs between stem cells and differentiating progenitors (Fig. 3a). Immunostaining showed that Polα180 signal at replicating centromeres was lower in GSCs than in SG progenitors (Fig. 3b), suggesting that reduced lagging-strand replicating machinery components is a characteristic of the GSC centromere environment (Fig. 3c). This observation is consistent with a previous report showing lower Polα180 levels in GSCs than in SGs in the *Drosophila* male germline^26^. We therefore asked whether reducing Polα is sufficient to induce asymmetric centromere inheritance in differentiating progenitors.

**Figure 3:**
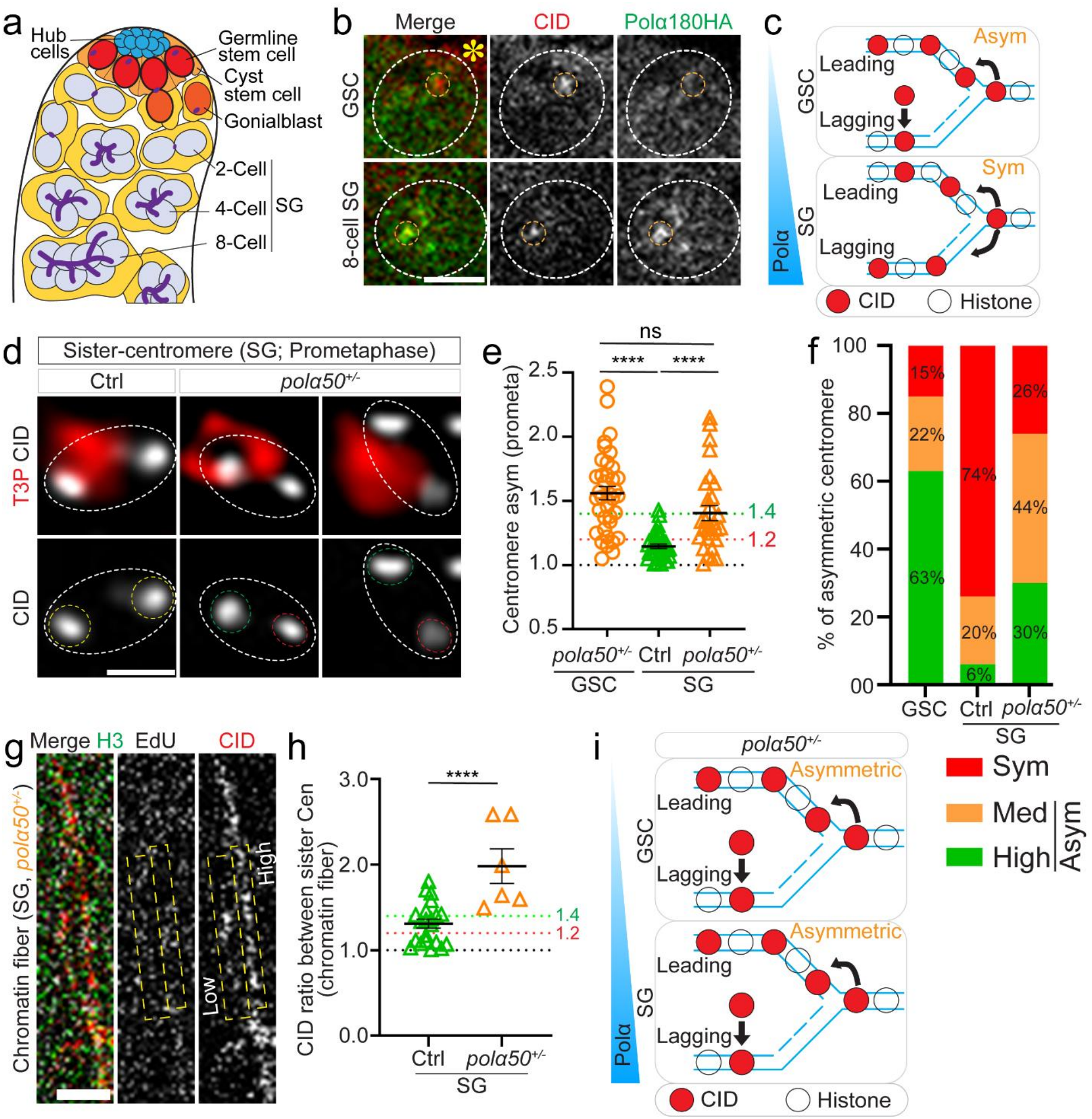
Reduced Polα converts spermatogonial progenitor centromeres into a GSC-like asymmetric state. a, Schematic of the *Drosophila* male testis apex showing hub cells, GSCs, GBs and differentiating SG cysts. **b,** Representative immunofluorescence images showing Polα levels at centromeres during replication in GSCs and 8-cell spermatogonial cysts. Centromeric Polα signal is lower in GSCs and increased in differentiating spermatogonia. **c,** Model illustrating the proposed relationship between Polα abundance and CID inheritance during germline differentiation. Low centromeric Polα in GSCs is associated with asymmetric recycling of pre-existing CID, whereas increased Polα at centromeres during differentiation promotes more symmetric CID recycling in spermatogonial progenitors. **d,** Representative prometaphase spermatogonial cells showing sister centromere CID distribution in control and *polα^+/−^* backgrounds. Control spermatogonia display largely symmetric sister centromeres, whereas Polα^+/−^ spermatogonia exhibit increased sister centromere asymmetry. **e,** Quantification of CID asymmetry at prometaphase sister centromeres in control GSCs, control spermatogonia (1.15±0.02-fold, n=35) and Polα^+/−^ spermatogonia (1.41±0.06-fold, n=29). Polα^+/−^ spermatogonia show increased CID asymmetry comparable to that observed in control GSCs (1.56±0.05-fold, n=37), whereas control spermatogonia remain comparatively symmetric. (Table S7). **f,** Quantification of the percentage of symmetric (1 to 1.2-fold), moderately asymmetric (1.2 to 1.4-fold) and highly asymmetric (1.4 > fold) sister centromere pairs in control GSCs, control spermatogonia and Polα^+/−^ spermatogonia. Polα^+/−^ spermatogonia show a shift from predominantly symmetric sister centromere pairs toward increased moderate and high asymmetry, resembling the distribution observed in GSCs. **g,** Representative chromatin-fiber images from Polα^+/−^ spermatogonia showing newly replicated sister centromeres. Pre-existing CID is recycled asymmetrically between sister centromeres in Polα^+/−^ spermatogonial progenitors. **h,** Quantification of CID asymmetry on newly replicated centromere fibers from control and Polα^+/−^ spermatogonia. Polα reduction increases CID asymmetry (1.98±0.2-fold, n=21) on newly replicated sister centromere fibers relative to control spermatogonia (1.31±0.05-fold, n=6). (Table S8). **i,** Model showing that reduced Polα in spermatogonial progenitors promotes biased recycling of pre-existing CID, producing a GSC-like asymmetric sister centromere state. Statistical analysis was done using unpaired t test: P<10^-4^ (****). Data are presented as mean ± s.e.m., as indicated. Each dot represents one newly replicated sister centromere pair or one sister centromere, as appropriate. Scale bar = 5μm (**b**), 0.5μm (**d**), and 500nm (**g**)

In *Drosophila*, *pola50* and *pola180* encode the two catalytic subunits of RNA Primase – DNA Polymerase a complex, Prim1 and PolA1, respectively. Prim1 synthesizes the RNA primer, whereas PolA1 extends the RNA primer with a short DNA segment (10-20bp) before Okazaki-fragment synthesis^26^. In *polα50* heterozygotes, GSCs retained centromere asymmetry comparable to that of wild-type controls shown previously^19^ (Fig. 3d-e), consistent with the relatively low-Polα state in GSCs. In contrast, progenitor SGs showed a marked increase in sister centromere asymmetry. Quantification revealed that prometaphase SGs from *polα50* heterozygotes acquired CID asymmetry comparable to that observed in wild-type GSCs, whereas wild-type SGs remained largely symmetric (Fig. 3e-f). Correspondingly, the fraction of symmetric sister centromere pairs was substantially reduced in *polα50* heterozygous SGs (Fig. 3f).

To determine whether this asymmetry originated during DNA replication, we examined newly replicated chromatin fibers. Quantification of chromatin fibers revealed that *polα50* heterozygous SGs exhibited robust asymmetric incorporation of parental CID immediately after replication, whereas wild-type SGs remained nearly symmetric (Fig. 3g-h). These findings demonstrate that reducing lagging-strand Polα component is sufficient to convert differentiating progenitors to a GSC-like mode of replication-coupled parental CID incorporation (Fig. 3i). Thus, lagging-strand polymerase represents a tunable regulator that can change sister centromere asymmetry during DNA replication.

### Reduced Polα promotes context-dependent centrosome orientation during germline dedifferentiation

Because reducing Polα induces stem cell-like centromere asymmetry in differentiating progenitors, we next asked whether it also promotes acquisition of stem cell-associated characteristics during dedifferentiation. Dedifferentiation allows differentiating SGs to become GSC-like cells following stem cell loss^31–33^. However, dedifferentiated GSCs often exhibit centrosome misorientation (Fig. 4a), which has been proposed to limit stem cell division and contribute to age-associated declines in male fertility^33,34^. We therefore examined centrosome orientation in control and Polα-reduced testes under conditions associated with germline dedifferentiation, including physiological aging, genetic ablation followed by recovery, and irradiation-induced regeneration, using both whole-animal heterozygotes and a strain with germline-specific Polα reduction.

**Figure 4:**
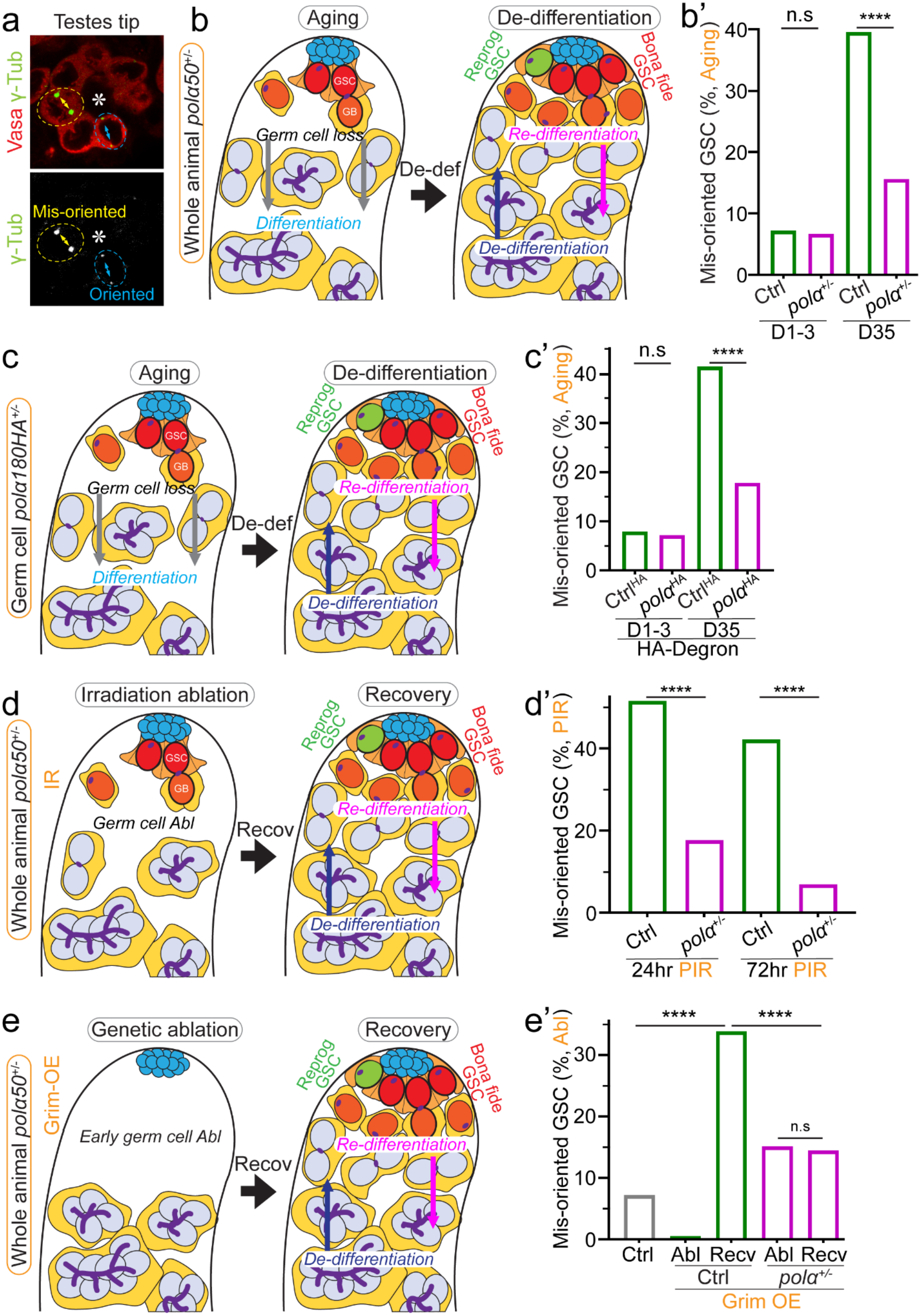
Reduced Polα promotes oriented centrosome in dedifferentiated germline stem cells during aging and following acute germ cell depletion. **a**, Representative confocal images of the *Drosophila* testis apex showing correctly oriented (blue double headed arrow) and misoriented (yellow double headed arrow) centrosomes in germline stem cells (GSCs) relative to the hub (asterisk). Testes were stained for Vasa (red, mark germ cells) and γ-Tubulin (green, mark centrosome). b, Schematic of the *Drosophila* testis apex illustrating age-associated germ cell loss and enhanced spermatogonial dedifferentiation in whole-animal *polα* heterozygotes (*polα50*^+/−^). Dedifferentiating spermatogonia (SGs) can replenish the GSC population, generating reprogrammed GSCs (green) alongside bona fide GSCs (red), which subsequently undergo differentiation. b′, Quantification of centrosome misorientation in GSCs from control and whole-animal *polα50*^+/−^ testes during aging. At 1–3 days, centrosome misorientation was comparable between control (7.19%) and *polα50*^+/−^ (6.69%) GSCs. At 35 days, centrosome misorientation increased to 39.58% in control GSCs but remained substantially lower (15.64%) in *polα50*^+/−^ GSCs. c, Schematic illustrating age-associated germ cell loss, SG dedifferentiation and GSC replenishment in testes with germline-specific *polα* heterozygosity *polα180HA*^+/−^. Dedifferentiated bona fide GSCs and reprogrammed GSCs are indicated in red and green, respectively. c′, Quantification of centrosome misorientation in control and germline-specific *polα180HA*^+/−^ GSCs during aging. At 1–3 days, both control (7.89%) and *polα180HA*^+/−^ (7.18%) GSCs exhibited 7% centrosome misorientation. At 35 days, centrosome misorientation increased to 41.58% in control GSCs compared with 17.85% in *polα180HA*^+/−^ GSCs. d, Schematic illustrating γ-irradiation-induced germ cell loss and subsequent SG dedifferentiation in whole-animal *polα50*^+/−^ testes. Irradiation induces acute germ cell depletion, stimulating GSC replenishment through dedifferentiation. Bona fide GSCs and reprogrammed GSCs are indicated in red and green, respectively. d′, Quantification of centrosome misorientation following γ-irradiation. At 24 hr post-irradiation (PIR), 59.18% of control GSCs exhibited centrosome misorientation compared with 19.40% of *polα50*^+/−^ GSCs. At the second assessed PIR time point (72 hr), centrosome misorientation was 42.25% in control GSCs compared with 7.69% in *polα50*^+/−^ GSCs. e, Schematic illustrating Grim-induced ablation of early germ cells in whole-animal *polα50*^+/−^ testes. Overexpression of the pro-apoptotic protein Grim depletes early germ cells, promoting dedifferentiation of surviving SGs and subsequent GSC replenishment. Bona fide GSCs and reprogrammed GSCs are indicated in red and green, respectively. e′, Quantification of centrosome misorientation following Grim-mediated germ cell ablation and recovery. Control testes exhibited 7.59% centrosome misorientation before ablation, a reported value of 0% (# GSC=0) following ablation, and 33.91% after recovery. In *polα50*^+/−^ testes subjected to Grim-induced ablation, centrosome misorientation was 15.15% at the post-ablation assessment and remained at 14.45% following recovery, indicating improved centrosome orientation in the replenished GSC population relative to recovered controls. Together, these results indicate that reduced Polα dosage preserves proper centrosome orientation during physiological aging and following experimentally induced germ cell depletion, consistent with improved organization of the replenished GSC population. Statistical analysis was done using Pearson Chi-Square test: P<10^-4^ (****) and P>0.05 (ns).

During physiological aging, control and *polα50^+/−^* testes exhibited similarly low frequencies of centrosome misorientation at 1–3 days after eclosion. By 35 days, however, centrosome misorientation increased significantly in control testes, whereas *polα50^+/−^* testes maintained a markedly lower frequency of misoriented centrosomes (Fig. 4b-b’). To determine whether this effect reflects a cell-autonomous function of Polα in the germline, we generated a strain with germline-specific reduction of PolA1, encoded by the *polα180* gene. Similar to testes from *polα50^+/−^* males, germline-specific reduction of PolA1 had little effect on centrosome orientation in young adults at days 1–3 but significantly suppressed the age-associated increase in centrosome misorientation observed in controls at day 35 (Fig. 4c-c’). These results indicate that reducing Polα complex components in male germ cells helps preserve proper centrosome orientation during aging in a largely cell-autonomous manner.

We next examined conditions in which dedifferentiation is actively induced during regeneration. Following γ-irradiation, *polα50^+/-^* testes exhibited significantly fewer misoriented centrosomes than controls at both 24– and 72-hours post-irradiation (Fig. 4d-d’). Additionally, the *grim* gene^43,44^ was turned on in early-stage germ cells using a temporally controllable system (*nos-Gal4ΔVP16*; *tubulin-Gal80^ts^*; *UAS-grim*), followed by a recovery period (Fig. 4e). Grim inhibits apoptotic antagonists and promotes apoptosis^45,46,47^. During recovery following this genetic ablation, *polα50^+/-^* testes displayed reduced centrosome misorientation compared with controls (Fig. 4e’). Thus, reduced Polα activity consistently promotes proper centrosome orientation during regenerative dedifferentiation following both physical damage and genetic ablation.

Together, these findings indicate that modest reduction of Polα enhances or preserves proper centrosome orientation in contexts associated with stem cell re-establishment, including physiological aging and regenerative dedifferentiation. These results further link replication-coupled centromere inheritance to a cellular feature characteristic of the GSC state.

### Reduced Polα induces stem cell-like microtubule dynamics and niche-directed nanotube-like structures

Because asymmetric microtubule dynamics is a characteristic feature of GSCs, we next asked whether the GSC-like centromere asymmetry induced by reduced Polα is accompanied by changes in cytoskeletal behaviors^19,35^. Live imaging over 10-15 hours revealed that control SGs showed microtubule emanation from both centrosomes with similar timing during the late G2-to-M transition (Fig. 5a, Fig. S3a, Movie S1). In contrast, *polα50^+/−^* SGs displayed temporally asymmetric microtubule activity, with one centrosome initiating robust microtubule dynamics earlier than the other (Fig. 5b, Fig. S3b, Movie S2). Quantification confirmed comparable microtubule activity between the two centrosomes in control SGs (Fig. 5c), whereas *polα50^+/−^* SGs exhibited significantly greater temporal asymmetry in microtubule activity (Fig. 5d).

**Figure 5:**
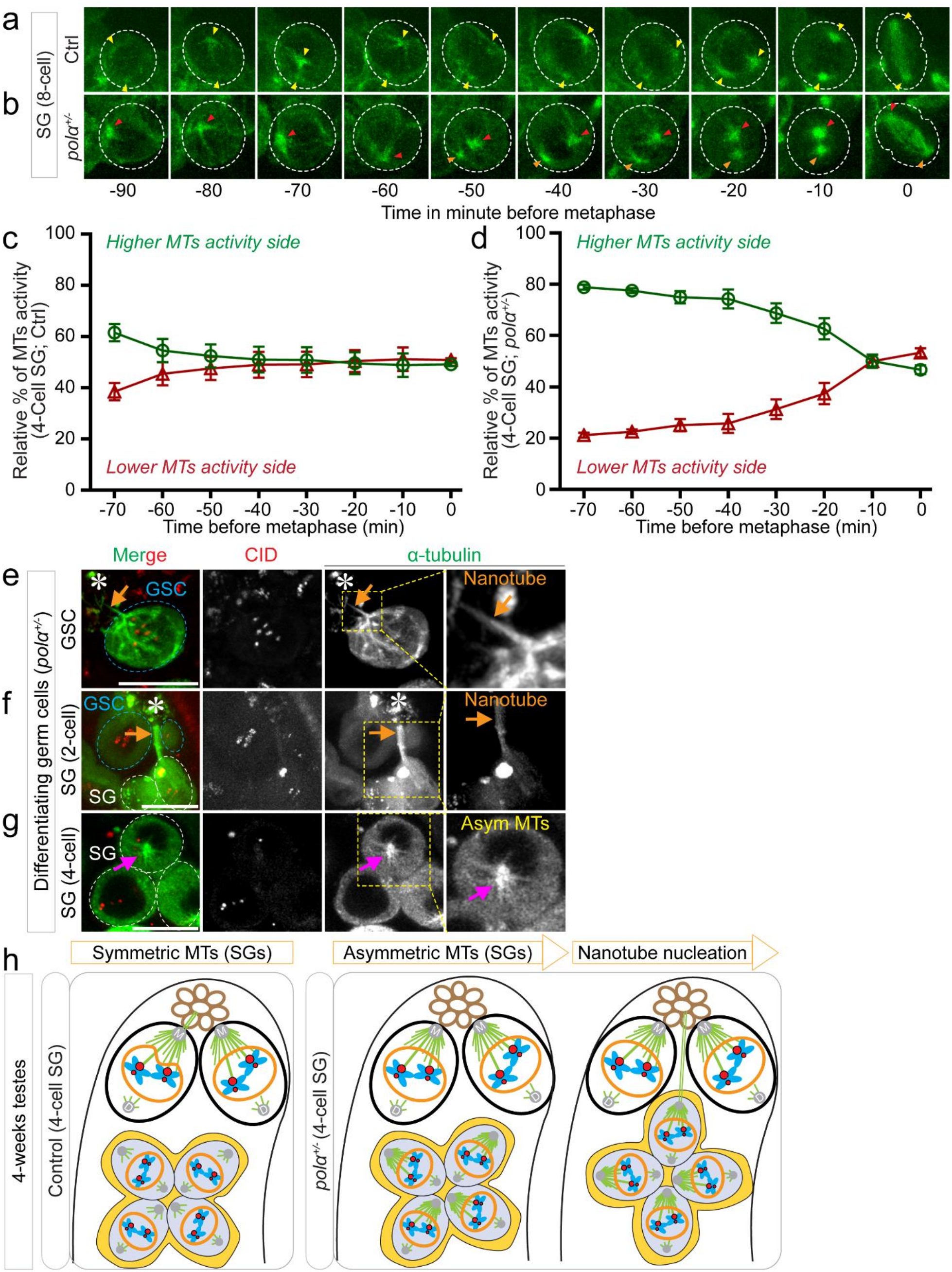
Reduced Polα induces temporal asymmetry in centrosomal microtubule activity and promotes nanotube-like extensions in spermatogonia. a,b, Representative time-lapse montages of spermatogonia (SGs) from 4-weeks old control (**a**) and whole-animal *polα50*^+/−^ (**b**) *Drosophila* testes expressing α-tubulin–GFP under *nanos*-Gal4 driver. Metaphase was designated as time 0, with preceding time points indicated in negative minutes. In control SGs (**a**), both centrosomes exhibited nearly simultaneous microtubule nucleation activity during late G2, maintaining comparable activity (yellow arrow heads) as cells progressed into mitosis (Movie S1). In contrast, *polα50*^+/−^ SGs (**b**) exhibited pronounced temporal asymmetry, with one centrosome initiating robust microtubule activity approximately 90 minutes (green arrow heads) before metaphase, preceding activation of the second centrosome at the G2/M transition [(∼ –50 min, red arrow head) (Movie S2)]. **c,d,** Quantification of the relative microtubule activity associated with the two centrosomes in control SGs (**c**; n = 9) and *polα50*^+/−^ SGs (**d**; n = 11). In control SGs, both centrosomes displayed comparable temporal profiles of microtubule activity. In contrast, *polα50*^+/−^ SGs exhibited distinct high– and low-activity centrosomes, revealing a temporal bias in centrosomal microtubule nucleation. Data are presented as mean ± s.e.m. at 10-min intervals before metaphase (Table S9). **e, f, g,** Representative Airyscan super-resolution images from live testes of 4-week-old whole-animal *polα50*^+/−^ males showing microtubule-associated cellular extensions and centrosomal asymmetry. **e,** A GSC displays a nanotube-like projection extending towards the hub (orange arrow and enlarged inset). **f,** A dedifferentiating SG located approximately one cell diameter away from the hub exhibits a similar nanotube-like extension directed towards the hub (orange arrow and enlarged inset). **g,** A four-cell SG cyst displays asymmetric centrosomal microtubule activity, with one centrosome exhibiting earlier microtubule nucleation than its counterpart (magenta arrow and enlarged inset). **h,** Schematic summarizing centrosomal microtubule dynamics and nanotube-like extension formation in the male germline. Whereas control SGs exhibit largely synchronous activation of the two centrosomes, reduced Polα dosage induces temporally asymmetric microtubule activity, together with microtubule-associated extensions towards the hub in GSCs and dedifferentiating SGs. Orange arrows indicate nanotube (**e**) and nanotube-like extensions (**f**); magenta arrows indicate the centrosome showing earlier microtubule activity (**g**); asterisks denote the hub. Data are presented as mean ± s.e.m. Scale bars, 2 µm (**a-b**) and 5 µm (**e-g**)

We next asked whether reduced Polα also affects interactions between dedifferentiating progenitors and the stem cell niche. Super-resolution live snapshots^35^ revealed an increase in hub-directed nanotube-like extensions in *polα50^+/−^* SGs (Fig. 5e). As expected, GSCs in *polα50^+/−^* testes extended prominent nanotube-like structures toward the hub^35^. Strikingly, SGs undergoing dedifferentiation also extended nanotube-like protrusions toward the hub, even when positioned approximately one cell diameter away (Fig. 5f). In contrast, 4-cell SGs located farther from the hub exhibited temporally asymmetric microtubule activity but did not form obvious nanotube-like structures (Fig. 5g). Thus, acquisition of asymmetric microtubule activity does not appear sufficient on its own to induce nanotube formation, suggesting that proximity to the niche provides an additional spatial cue for this structural feature. Together, these results indicate that modest reduction of Polα in progenitor cells induces multiple coordinated GSC-associated features, including temporally asymmetric microtubule dynamics and niche-directed nanotube formation during dedifferentiation (Fig. 5h).

To determine whether these cellular changes are accompanied by improved germline organization during aging, we performed live imaging of testes from 4-week-old males. In *polα50*⁺/⁻ testes, early germ cells maintained their spatial organization at the testis apex and remained mitotically active, as illustrated by the outlined mitotic GSCs, GBs and SGs (Movie S3). In contrast, although germ cells in 4-week-old males testes remained mitotically active, illustrated by the outlined mitotic GBs and SGs (Movie S4). They exhibited displacement away from the testis apex, as exemplified by a 2-cell SG cyst (outlined in magenta) that drifted away following mitosis (Movie S4). These observations suggest that age-associated deterioration of germline homeostasis involves not only GSC loss but also compromised spatial organization and maintenance of early germ cells. Modest reduction of Polα appears to counteract this age-associated deterioration by preserving early germ cell organization at the testis apex.

### CID overexpression synergizes with Polα reduction to improve male germline function during aging

Centromere size decreases during germline differentiation, and recent studies suggest that differentiation-associated reduction of CID is a conserved feature of male germline differentiation in both *Drosophila* and mice^23,36,37^. We hypothesized that this reduction in centromere size may contribute to the more limited regenerative capacity of more differentiated progenitors. Although Polα reduction enhanced stem cell-like sister centromere asymmetry, it did not reverse the differentiation-associated decline in CID levels (Fig. S4a). Therefore, we next asked whether modestly increasing CID abundance could further restore a stem cell-like centromere state.

To test this, we modestly overexpressed CID in the *polα50* heterozygous background and measured total CID levels across different cell populations in adult testes, including hub cells, GSCs, and 4-, 8-, and 16-cell SGs (Fig. S4b). As expected, control testes exhibited a progressive reduction in CID levels during germline differentiation (Fig. 6a). In contrast, CID overexpression in the *polα50* heterozygotes background prevented the normal differentiation-associated decline in CID levels, maintaining CID abundance in differentiating progenitors closer to that detected in GSCs (Fig. 6b-c and Fig. S4c).

**Figure 6:**
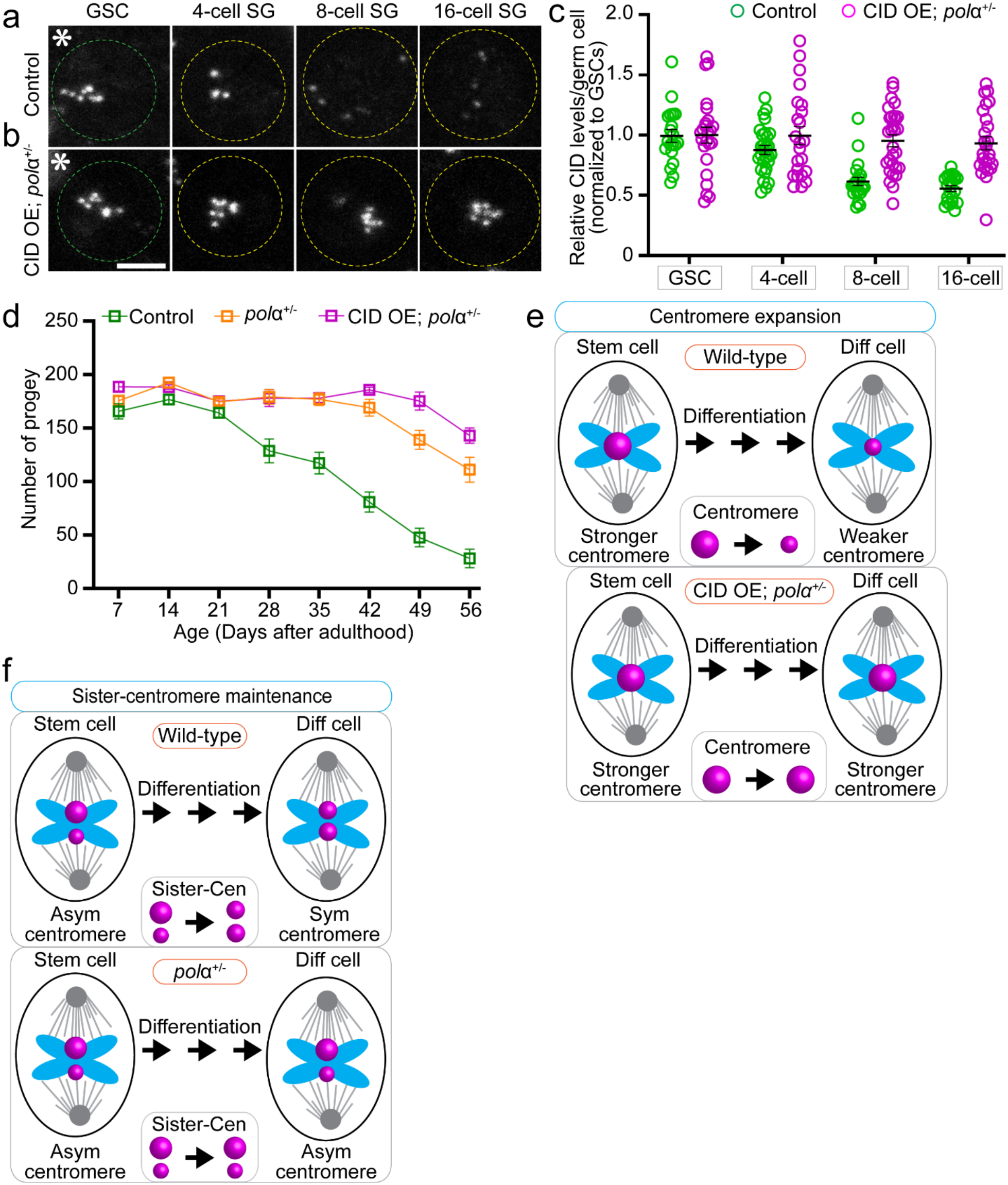
CID overexpression maintains centromeric CID during germline differentiation and enhances fertility in Polα-reduced males during aging. a, b, Representative fluorescence images of germline stem cells (GSCs) and differentiating spermatogonia (SG) cysts at the 4-, 8– and 16-cell stages from control (**a**) and CID-overexpressing *polα*50^-/+^ (**b**) *Drosophila* testes. Centromeric CID fluorescence decreases progressively during differentiation in control germ cells, whereas CID overexpression in the *polα50* heterozygous background maintains elevated centromeric CID levels in differentiating SGs. **c,** Quantification of centromeric CID fluorescence intensity (normalized to GSC fluorescence mean intensity) in GSCs and 4-, 8– and 16-cell SG cysts from control and CID-OE; *polα*50^-/+^ testes. Control germ cells exhibit a progressive decline in centromeric CID fluorescence during differentiation [GSC=1±0.05 (n=21), 4-cell=0.89±0.04 (n=29), 8-cell=0.61±0.03 (n=23), and 16-cell=0.55±0.03 (n=22)], whereas CID overexpression in the *polα* heterozygous background attenuates this decline, maintaining higher CID levels in differentiating SGs [GSC=1±0.06 (n=24), 4-cell=0.99±0.07 (n=24), 8-cell=0.95±0.05 (n=29), and 16-cell=0.93±0.05 (n=25)]. Statistical analysis was done using Two-Way ANOVA, for differentiation factor: P<10^-4^ (****), for genotype factor: P<10^-4^ (****), and for interaction: P<0.0012 (**). (Table S10). **d,** Analysis of male fertility during aging in control (green), *polα*50^-/+^ (magenta) and CID-OE; *polα*50^-/+^ (orange) flies. Fertility was assessed at 7-day intervals from day 7 to day 56 using the assay described in Methods. Combined CID overexpression and reduced Polα dosage enhances the maintenance of male fertility during aging compared with the respective controls. Data are presented as mean ± s.e.m.. Statistical comparisons were performed using two-way analysis of variance (ANOVA), with age and genotype as experimental factors [P values for age p < 10^-4^ (****), genotype p < 10^-4^ (****) and interaction p < 10^-4^ (****)], and two-way analysis of variance (ANOVA) between *polα*50^-/+^ (magenta) and CID-OE; *polα*50^-/+^ (orange) flies [P values for age p < 10^-4^ (****), genotype p < 0.0015 (**) and interaction p < 0.0319 (*)]. (Table S11). **e,** Schematic illustrating the progressive reduction in centromeric CID during differentiation from GSCs to 4-, 8- and 16-cell SG cysts in control testes. Combined CID overexpression and reduced Polα dosage counteract this decline, preserving centromeric CID abundance in differentiating germ cells. **f,** Model illustrating the effect of reduced Polα dosage on sister centromere asymmetry during male germline differentiation. In control testes, GSCs exhibit asymmetric sister centromere CID inheritance, whereas differentiating SGs predominantly display more symmetric sister centromere CID distributions. Reduced Polα dosage promotes asymmetric sister centromere CID inheritance in differentiating SGs, extending the stem cell-associated centromere asymmetry into the progenitor population.

These findings suggest that the GSC-associated centromere state has at least two complementary features: asymmetric distribution of CID between sister centromeres and maintenance of higher overall CID levels. However, reduced Polα promotes asymmetric CID incorporation and modest CID overexpression restores CID abundance in differentiating progenitors. We therefore asked whether carrying both features would have functional consequences for germline activity during aging. Male fertility was monitored from D7 throughout D56 in control, *polα50* heterozygous, and CID-overexpressing *polα50* heterozygous males. While control males exhibited a progressive decline in fertility from D21 to D56, CID overexpression in the *polα50* heterozygous background increased progeny production during aging and further enhanced fertility relative to *polα50* heterozygotes alone after D42 (Fig. 6d).

Together, these findings demonstrate that increasing centromeric CID abundance enhances the functional benefits associated with Polα reduction during reproductive aging. Thus, asymmetric sister centromere distribution and maintenance of CID abundance represent complementary features of the stem cell centromere state that together support germline function and reproductive output during aging (Fig. 6e-f).

## Discussion

This study identifies replication-coupled CID inheritance as a mechanism through which DNA replication generates epigenetic differences between genetically identical sister chromatids. By directly visualizing newly replicated sister centromeres *in vivo*, we show that parental CID is asymmetrically recycled immediately following DNA replication in *Drosophila* GSCs, whereas this asymmetry is substantially reduced upon germline differentiation. Modest reduction of the lagging-strand polymerase Polα was sufficient to induce a GSC-like pattern of asymmetric CID distribution between sister centromeres in differentiating SGs, linking the extent of centromere asymmetry to replication dynamics. This asymmetry was accompanied by differential CENP-C enrichment and requires the CID chaperone CAL1. Together, these findings identify DNA replication as more than a mechanism for genome duplication: the intrinsic asymmetry of replication can also generate distinct centromeric states between sister chromatids. In the germline, this asymmetry promotes cellular plasticity, tissue regeneration, and reproductive fitness.

### Replication-strand asymmetry helps establish sister centromere identity during S phase

Our findings place S phase as a critical step in the establishment of sister centromere asymmetry. Previous studies have shown that parental histone inheritance can be influenced by the intrinsic asymmetry of leading– and lagging-strand DNA synthesis, with certain replisome components serving as chaperones to recycle parental histones onto nascent DNA^2–5,24,25^. Our results extend this principle to centromeric chromatin by demonstrating that parental CID recycling is biased relative to replication-strand identity. The reciprocal relationship between parental CID and PCNA enrichment suggests that centromeres exploit replication-fork asymmetry to establish unequal inheritance of CID between sister chromatids, with preferential retention of parental CID onto the leading strand-associated sister.

Because centromere identity depends on the inheritance and maintenance of CID rather than on a unique underlying DNA sequence, even a modest bias in parental CID recycling could be amplified through subsequent kinetochore assembly and maturation. The accompanying asymmetry in CENP-C provides evidence that differences established during replication are propagated to other components. Thus, replication-coupled chromatin inheritance may provide an early molecular step through which sister chromatids acquire distinct epigenetic identities before their subsequent segregation during asymmetric stem cell division.

### CAL1 and Polα connect DNA replication with asymmetric centromere state

The identification of CAL1 and Polα as regulators of this process provides a mechanistic framework linking replication dynamics to centromere inheritance. CAL1 has long been recognized as the dedicated CID/CID chaperone in *Drosophila*^27,28^, but its role during replication-coupled inheritance of parental CID has been less clear. We find that CAL1 associates with centromeres during S phase and is itself asymmetrically distributed between newly replicated sister centromeres. Downregulation of CAL1 abolished the asymmetry of both CID and CENP-C, indicating that CAL1 is required for the establishment or maintenance of asymmetric centromeric states during replication. Whether CAL1 preferentially captures recycled parental CID, stabilizes CID on one sister centromere, or coordinates CID inheritance with CENP-C-dependent centromere maturation remains to be determined. Our results further identify Polα as a tunable regulator of this process. Previous studies have implicated lagging-strand polymerases in parental histone transfer^5,24,25^, and our results suggest that similar principles apply to centromeric chromatin. Modest reduction of Polα was sufficient to induce robust CID asymmetry in differentiating SGs, while having little additional effect on the already asymmetric centromeres in GSCs. This developmental difference is consistent with the relatively low Polα levels detected in GSCs^26^ and suggests that the replication environment may set the extent to which parental CID is asymmetrically recycled. One possible explanation is that modestly reduced lagging-strand synthesis prolongs the temporal window during which parental CID can be preferentially recycled onto one sister centromere. Alternatively, Polα reduction may increase the asynchrony between leading- and lagging-strand synthesis at centromeric regions, thereby enhancing the preferential recycling of parental CID to the leading strand-associated sister. These possibilities are not mutually exclusive and will require direct analysis of replication dynamics at centromeres across different developmental stages.

### Centromere asymmetry and CID abundance represent complementary features of the stem cell centromere state to support germline regeneration

An important conceptual advance from this study is that stem-cell-associated centromere state comprises both qualitative and quantitative features. Qualitatively, replication-coupled asymmetric inheritance generates unequal parental CID between sister centromeres. Quantitatively, overall centromeric CID abundance decreases during germline differentiation^23,36,37^, providing a second dimension of centromere state that can influence the amount of CID available for subsequent kinetochore assembly. These two features can be uncoupled: reducing Polα preferentially enhances sister centromere asymmetry, whereas modest CID overexpression counteracts the differentiation-associated decline in centromeric CID abundance.

Notably, combining these manipulations further enhanced germline function during reproductive aging. These findings suggest that asymmetric inheritance and centromeric CID abundance represent complementary features of a stem cell state. The ability to manipulate these features independently provides a framework for understanding how centromeric chromatin state can cooperate to support efficient regeneration in an adult stem cell lineage.

### Stem cell centromere states are associated with cellular polarity and germline homeostasis

The cellular consequences of this centromere state extend beyond sister chromatid inheritance. Reduced Polα activity promoted proper centrosome orientation, under conditions in which centrosome misorientation becomes prominent, including physiological aging and regenerative dedifferentiation^32–34^. At the same time, Polα reduction induced temporally asymmetric microtubule dynamics and increased hub-directed nanotube-like extensions^19,35^ in differentiating progenitors. Together, these observations suggest that replication-coupled centromere programming is accompanied by coordinated changes in cellular behaviors associated with the stem cell state.

Notably, live imaging of aged testes further revealed that mitotic activity alone may not be sufficient to sustain germline homeostasis, as early germ cells in control testes exhibited displacement from the testis apex despite remaining mitotically active. In contrast, reduced Polα preserved the spatial organization of early germ cells during aging. These observations suggest that the acquisition of stem cell-associated cellular features may contribute not only to regenerative dedifferentiation but also to the long-term preservation of germline architecture and tissue homeostasis.

The spatial regulation of these phenotypes provides additional insight into their relationship. For example, distal SGs exhibited asymmetric microtubule activity but did not show obvious nanotube-like extensions, whereas SGs positioned closer to the hub were capable of forming hub-directed protrusions (Fig. 5). Thus, acquisition of asymmetric microtubule dynamics does not appear sufficient on its own to induce nanotube formation, suggesting that additional spatial cues from the stem cell niche contribute to this structural response. These findings raise the possibility that replication-coupled centromere states participate in the broader re-establishment of stem cell polarity during dedifferentiation. Whether asymmetric centromeres directly influence centrosome and microtubule behavior through differential kinetochore properties, or whether these processes are coordinated in parallel by broader developmental programs, remains an important question for future investigation.

### DNA replication acts as a developmental regulator of epigenetic plasticity

More broadly, our findings support a view of DNA replication as an active contributor to developmental regulation of chromatin state and cell fate. Replication has conventionally been considered primarily a process that that faithfully duplicates the genome while preserving epigenetic information^7,8^. In the *Drosophila* male germline, our results indicate that modulating replication can also generate asymmetry in the inheritance of specialized chromatin components, thereby creating distinct epigenetic states between genetically identical sister chromatids. In an adult stem cell lineage, this mechanism is developmentally regulated and can be modulated through the level of a replication polymerase, providing direct connections between replication dynamics and stem cell-associated tissue regeneration and long-term tissue maintenance.

This framework raises the possibility that replication-coupled asymmetry may represent a broader mechanism for generating epigenetic diversity in other stem cell systems, specialized chromatin domains, and developmental contexts. Such mechanisms could allow cells to link genome duplication to the acquisition or maintenance of distinct cellular states. Determining how widely replication-coupled processes are used to regulate inheritance of specialized chromatin, and how these mechanisms are integrated with developmental contexts and niche-derived signals, will be important for understanding how stem cells acquire cellular plasticity while sustaining long-term genome stability.

## Materials and Methods

### Lead Contact and Materials Availability

Further information and requests for resources and reagents should be directed to and will be fulfilled by the Lead Contact, Rajesh Ranjan, and Xin Chen.

Materials Availability Statement: Fly lines generated in this study will be available upon request.

### Experimental Model and Subject Details

#### Transgenic *Drosophila melanogaster* (fly) strains

Fly stocks were raised using standard Bloomington medium at 18°C, 25°C, or 29°C as noted. The following fly stocks were used: *hs-flp* on the X chromosome (Bloomington Stock Center BL-26902), *nos-Gal4* on the 2nd chromosome^38^, *UASp-FRT-H3-eGFP-PolyA-FRT-H3-mCherry* on the 3^rd^ chromosome as reported previously^39^, *UASp-FRT-H3-mCherry –PolyA-FRT-H3-eGFP* on the 3^rd^ chromosome as reported previously^39^, *UAS-α-Tubulin-GFP (*Bloomington Stock Center BL-7373) on the 3^rd^ chromosome, *UAS-cal1-shRNA* (Bloomington Stock Center BL-41716) on the 3^rd^ chromosome, *UAS-cal1-shRNA* (Bloomington Stock Center BL-55730) on the 2^nd^ chromosome, and *nos-Gal4 (without VP16)/Cyo; tub-Gal80^ts^/TM6B* (from Yukiko Yamashita, University of Michigan, Ann Arbor, Michigan, USA). *The GFP-cid* (Bloomington Stock Center BL-25047) on the 2^nd^ chromosome is a genomic transgene line and used as a slight over-expression of CID.

The *pol*α*50* P-element insertion (BL-27205) was verified previously in the lab by sequencing to be a null allele^26^. Sequencing confirmed that the P-element is inserted at a position nine base pairs downstream of the start codon. This allele results in an early stop codon that very likely represents a null loss-of-function allele of the *pol*α*50* gene. This allele is not homozygous viable and is maintained as a heterozygous stock over a balancer chromosome. All experiments using the *pol*α*50^+/−^* background were outcrossing the *pol*α*50*/*Balancer* stock to a WT stock to have the *pol*α*50* P-element insertion allele over a WT chromosome.

#### Generating knock-in *Drosophila melanogaster* (fly) strains

In collaboration with Fungene Inc. (Beijing, China), the following fly lines were generated using the CRISPR-Cas9 technology: CG613329 (*cid*) with Dendra2 tag at the internal site (between 118^th^ –119^th^ codon), in order to generate the following fusion protein: CID N term-Dendra2-CID C term; CG5148 (*cal1*) with Dendra2 tag at the 5′ immediately downstream of the START codon, in order to generate the following fusion protein: Dendra2-CAL1.

### Immunostaining

Immunofluorescence staining was performed using standard procedures^39,40^. For immunofluorescence staining, testes from young (0-2 day old or aged as noted) flies were dissected in the PBS buffer. Samples were then fixed in 4% formaldehyde in phosphate-buffered saline (PBS) for 10 minutes at room temperature, washed thrice for 15 minutes per wash in PBST (PBS with 0.1% Triton X-100) for at least 10 minutes and blocked for at least 30 minutes in PBST with 3% bovine serum albumin at room temperature. Samples were incubated for 16 hours at 4°C in primary antibodies. Then sample were washed thrice for 15 minutes per wash in PBST and incubated in a 1:1000 dilution of Alexa Fluor-conjugated secondary antibody (from Molecular Probes) in PBST for 2 hours at room temperature. Sample were washed quickly three times with PBST and then four times 10 minutes with PBST. Samples were mounted for microscopy in Vectashield antifade mounting medium (Vector Laboratories, Cat# H-1400) with/without DAPI. Slides were examined using Zeiss SPE confocal microscope, or Zeiss LSM 800 confocal microscope with Airyscan, or Zeiss Stellaris confocal microscope with 63x oil immersion objectives. Images of separate fluorochromes from multiple stained tissues were collected individually and combined using Fiji and Adobe illustrator (Adobe).

### Compromised *pol*α expression in the adult flies

The *pol*α*50 heterozygous; UAS-H3-EGFP* flies were crossed with *nanos-Gal4* flies to generate *nos-Gal4 > pol*α*50 heterozygous; UAS-H3-EGFP* male flies, or *pol*α*50 heterozygous; UAS-H3-EGFP* flies were crossed with *nanos-Gal4; Bam-Gal80* flies to generate *nos-Gal4, Bam-Gal80> pol*α*50 heterozygous; UAS-H3-EGFP* male flies. Crosses were maintained at 25°C. UAS-Gal4 allows expression in the germ cells including GSCs whereas Bam-Gal80 inhibits expression in progenitor germ cells resulting in GSCs specific expression. Dissected testes were then placed in Schneider’s medium containing 20 μM EdU for 10 min or without EdU as noted. Samples were then fixed and immunostained using standard whole mount procedures.

### Generation of chromatin fibers from the *Drosophila* male germ line

Chromatin fibers were prepared as previously described^3^. Briefly, after adding EdU to the testis samples and incubating for 15 min, lysis buffer was added [100 mM NaCl, 25 mM tris-base, and 0.2% Joy detergent (pH 10)]. The testis tip was then micro dissected on the slide, and the rest of the testis was removed. Cells were allowed to fully lyse for approximately 5 min, and then a sucrose/formalin (1 M sucrose; 10% formaldehyde) solution was added and left for 2 min to incubate, before a cover slip was gently placed on the top. The slide was then transferred to liquid nitrogen for 2 min before the cover slip was removed. The slide was then transferred to 95% ethanol for 10 min at −20°C in a freezer. Afterward, the slide was fixed in 1% PFA for 1 min. Samples were washed three times in a Coplin jar with 1× PBST followed by blocking the sample with 3% BSA in 1× PBST for 30 min. Primary antibodies were then added for overnight incubation in a humidity chamber at 4°C. To assess CID asymmetry, anti-PCNA, anti-CID, and anti-CENP-C primary antibodies were added to chromatin fibers from the testes from the males with the following genotypes: each of the drivers (*nos-Gal4* itself, *nos-Gal4*Δ*VP16; bam-Gal80* combination, or *bam-Gal4* itself) crossed with *UASp-FRT-H3-EGFP-FRT-H3-mcherry* without *hs-flp*. After the incubation with the primary antibodies, the slides are washed in a Coplin jar with 1× PBS. Then, the secondary antibodies were added and incubated for 2 hours at room temperature in a humidity chamber. The click chemistry was performed to label EdU following the manufacturer’s instruction. When DNA needs to be labeled, Hoechst is included at 1:1000 to stain the samples. In addition, for samples that need DNA labeling, ProLong Gold Antifade Mountant with DNA Stain 4′,6-diamidino-2-phenylindole (DAPI; Thermo Fisher Scientific, catalog no. P36931) was used. For samples that do not need DNA labeling, ProLong Diamond mounting media without DAPI (Thermo Fisher Scientific, catalog # P36961) was used.

### Quantification of chromatin fibers

All fiber analyses were performed using Java image processing program FIJI. To capture localized distribution of CID and other proteins on chromatin fibers, images were imported into FIJI and line plots were drawn across sister chromatids to measure average fluorescence intensity at the specified region. Most fibers have relatively short separable regions, and hence the entire fiber was used for quantification.

To quantify the symmetry/asymmetry between sister chromatids, either the high CID side used to denote the asymmetric side/nominator, or the PCNA-enriched side used to denote the lagging strand. To measure CID distribution differences between sister chromatids, newly replicated regions on the chromatin fiber are selected. To effectively compare CID distribution patterns across multiple data sets, we divided fluorescence intensity from the brighter sister chromatin fiber segment by the fluorescence intensity from the less bright sister chromatin fiber segment, to generate a ratio of the relative difference between sister chromatids.

The region with no overlap with any of the chromatin fibers was used as a background signal for subtraction from the measured signals from both strands. The ratio of signals = log_2_ (CID high − background signal)/(CID low − background signal).

### Heat shock scheme

Flies with *UASp*-dual color histone transgenes were paired with the *nos-Gal4* driver. Flies were raised at 18°C throughout development until adulthood to avoid pre-flip^39^. Before heat shock, 1–3-day old males were transferred to vials that had been air-dried for 24 hours. Vials were submerged underneath water up to the plug in a circulating 37°C water bath for 90 minutes and recovered in a 29°C incubator for indicated time before dissection for immunostaining experiments.

### Live cell imaging

To examine the temporal dynamics of cellular processes during asymmetric GSC divisions, we conducted live cell imaging with high temporal resolution (e.g., 30sec, 60sec or 5min interval as mention in the figure legend and supplemental movie legend). To perform live cell imaging, adult *Drosophila* testes were dissected in a medium containing Schneider’s insect medium with 200 μg/ml insulin, 15% (vol/vol) FBS, 0.6x pen/strep, with pH value at approximately 7.0, which we called “live cell medium.” Testes were then placed on a Poly-D-lysine coated FluoroDish (World Precision Instrument, Inc.), which contains the live cell medium as described. All movies were taken using a spinning disc confocal microscope (Zeiss) equipped with an evolve^-TM^ camera (Photometrics), using a 63x Zeiss objective (1.4 NA) at 25°C. The ZEN 2 software (Zeiss) was used for acquisition with 2×2 binning. Mitotic cells were used to reconstruct 3-D movies using Imaris software (Bitplane).

### High-resolution live snapshot

To examine the temporal dynamics of cellular processes and the interaction between cellular components during asymmetric GSC divisions, we conducted live snapshot cell imaging with a high spatial resolution (Airyscan). To perform live snapshot, adult *Drosophila* testes, either expressing GFP-α-tubulin or GFP-α-tubulin and Lamin-mCherry, were dissected in live cell medium (containing Schneider’s insect medium with 200 μg/ml insulin, 15% (vol/vol) FBS, 0.6x pen/strep, with pH value at approximately 7.0). Testes were then placed on a Poly-D-lysine coated FluoroDish (World Precision Instrument, Inc.), which contains the live cell medium as described. Testes were incubated at room temperature for ∼2-3 hr (incubate longer if needed) before imaging to stabilize the tissue in ex-vivo condition and to minimize the interference due to movement. To see kinetochores are attached to microtubules (K-fiber) adult’s testes expressing mCherry-α-tubulin and CID-Dendra2 were dissected and placed into ice (cold) briefly for ∼5 min. Brief cold treatment depolymerizes most of the unattached microtubules but not attached microtubules; this would allow better visualization of K-fibers. All live snapshot was taken using Zeiss LSM 800 confocal microscope with AiryScan super-resolution module equipped with highly sensitive GaAsP (<u>Ga</u>llium <u>A</u>r<u>s</u>enide <u>P</u>hosphide) detectors using a 63x Zeiss objective (1.4 NA) at ∼20°C.

### Super-resolution STED imaging

Super-resolution chromatin fiber images were acquired using a Leica TCS SP8 STED microscope with a 1.4 NA 100× STED white objective. Immunostaining experiments were performed to enhance specimen brightness and photostability for STED microscopy. Secondary antibody fluorophore conjugates were empirically selected for STED performance. The optimal three-color separation was performed with the 592 nm continuous wave (CW) and 775 nm pulsed depletion lasers (Alexa 488 with STED 592 nm, Alexa 568 with STED 775 nm, and Alexa 647 with STED 775 nm). Images were acquired as single *z* planes for isolated fibers, in order to minimize drift between channel acquisitions. Instrument aberration and blurring was corrected with post-acquisition deconvolution using the Scientific Volume Imaging (SVI) Huygens Professional software package, which achieved improved calculated/theoretical PSFs via complete integration with the Leica LAS-X software and hardware. Detailed instrument acquisition and post-processing settings are available upon request.

### Centromere size analysis during Differentiation and De-differentiation

Quantification of the total CID signal per germ cell was performed following a previously established method.^19,41^ Briefly, un-deconvolved raw images were collected as 2D Z-stacks and saved as un-scaled 16-bit TIFF files. Fluorescence signals were manually quantified using Fiji (ImageJ). A circular region of interest (ROI) was drawn around the entire fluorescence signal for each germ cell (CID-GFP signal). An identical-sized circle was drawn in an adjacent background area. The raw integrated density (RawIntDen), representing the sum of pixel gray values within each ROI, was determined for both signal and background regions. The net fluorescence signal (Foreground signal) was calculated by subtracting the background signal from the raw signal. The total fluorescence per gamete was then determined by summing the background-corrected fluorescence from all Z-stacks. All CID quantifications were conducted using this approach. The total amount of CID present at the centromere would directly correlate with the centromere size and be used for the comparison.

### Fix cell imaging

To examine the spatial dynamics of cellular processes and spatial localization of cellular components during asymmetric GSC divisions, we conducted fixed cell imaging with high spatial resolution. After immunostaining, images were taken using Zeiss LSM 780 confocal microscope, or Zeiss LSM 800 confocal microscope with Airyscan with 63x oil immersion objectives. Airyscan high resolution imaging was performed to resolve sister centromeres, sister centromeres and sister kinetochores, to detect microtubules, NEBD and to detect microtubules-centromeres attachment in normal cells, as well as to resolve sister centromeres in *cal1*-KD and NZ release, to detect microtubules-centromeres attachment, and loss of polarized NEBD in NZ-treated cells. Images were processed using Imaris software (3D image reconstruction) and Fiji software (to quantify the total amount of protein “RawIntDen” or to generate maximum intensity projection).

### Knockdown of cal1 in the germline of adult testes

The UAS-cal1-shRNA flies were crossed with nanos-Gal4 (without VP16); tub-Gal80^ts^ flies to generate tub-Gal80^ts^, nos-Gal4 (Ctrl), tub-Gal80^ts^, nos-Gal4 > mCherry shRNA (Ctrl KD), and tub-Gal80^ts^, nos-Gal4 > cal1 shRNA (cal1 KD) male flies. Crosses were maintained at 18°C (permissive temperature for Gal80^ts^) to keep the Gal4 repressed therefore no CAL1 knockdown during development. After eclosion flies were shifted to the 29°C (restrictive temperature for Gal80^ts^) for 2-10 days.

### Centrosome orientation assay

During aging or regeneration, both dedifferentiated GSC-like cells and bona fide GSCs were evaluated using centrosome orientation as a criterion, as shown previously^32^ and illustrated (purple dot = centrosome). Centrosomes were immunostained using anti-γ-Tubulin^34^. Centrosome misorientation is defined as neither of the two centrosomes being within the 90° hub–GSC interface. Centrosomes were scored to be oriented when one of two centrosomes is within the 90° hub–GSC interface.

### *Drosophila* male fertility assays

*polα*50 P-element insertion flies were maintained over a balancer on the 3rd chromosome. The *polα*50^+/-^ flies used for fertility assays are from outcrossing the *polα*50/Balancer stock with y,w flies at 25°C to generate the F1 progeny, where the *polα*50 P-element insertion allele is over a wild-type chromosome. A CID-GFP genomic transgene were used for slight CID overexpression strategy to get either CID-GFP or CID-GFP; *polα*50^+/-^ flies lines. As a control, y,w flies were crossed to another wild-type strain Oregon R (OR) flies to generate y,w/OR. The F1 progeny for *polα50^+/-^*, or CID-GFP, or CID-GFP; *polα50^+/-^* and control were collected on the day they eclosed and aged simultaneously in separate vials. For male fertility assays, the F1 *polα50^+/-^*, or CID-GFP, or CID-GFP; *polα50^+/-^* and control males were aged at 25°C for the mentioned period of time with females. Vials were flipped every five days to prevent mixture with F2 progeny. When male flies (*polα50^+/-^*, or CID-GFP, or CID-GFP; *polα50^+/-^* and control) reached the desired age, one male was put into a new vial with three virgin y,w females. These flies were allowed to mate for five days, and then the parents were tossed away. Only those vials with all four parents (1 male and 3 female) alive after the 5-day mating period were retained for fertility assay. If any of the four parental flies died during the 5-day mating period, those vials were excluded from data collection and analyses. All F2 progeny were counted for 16-17 days after tossing the parent flies. Each mating from one male with three y,w females was recorded as one data point.

### Treatment with Ionizing Radiation

Adult male flies (0-3 days post-eclosion) were maintained with females on standard yeast-containing medium and exposed to 75 Gy of γ-irradiation using a Gammacell 3000 Elan irradiator equipped with a Cesium-137 source. Testes were dissected at 24 and 72 hr post-irradiation, fixed, and processed for immunostaining.

### Genetic depletion and Dedifferentiation assay

GSCs and early-stage germ cells (up to 4-cell spermatogonia) were depleted using genetic manipulation of the pro-apoptotic gene, *grim*. The *UAS-grim* flies (were crossed with *nanos-Gal4DVP16; tubulin-Gal80^ts^* and grown at 18°C to prevent *grim* expression, which is only turned on when shifting flies to 31°C to inactivate Gal80. The *nanos-Gal4DVP16; tubulin-Gal80^ts^*>*UAS-grim* flies were kept at 31°C for four days, which ablates early-stage germ cells (Abl in Fig. 4b). After 4-day ablation, flies were recovered at 18°C for another four days, when *grim* expression was inhibited again (Recv in Fig. 4c). After recovery, all GSCs including dedifferentiated GSC-like cells and *bona fide* GSCs were evaluated by immunostaining using anti-γ-Tubulin as the centrosome marker (Yamashita et al., 2003) and anti-Stat92E as the stemness marker (Kiger et al., 2001; Leatherman and Dinardo, 2010; Tarayrah et al., 2015; Tulina and Matunis, 2001).

### Quantification and Statistical Analysis

#### The 3D quantification of movies and fix images

To quantify the amount of proteins segregated during asymmetric GSC divisions and symmetric SG divisions, we conducted a 3D quantification by measuring the fluorescence signal in each plane from the Z stack. The 3D quantification was done at different cell cycle stages (as labeled in the corresponding figures) in GSCs and SGs, using time lapse movie with *cid-Dendra2*, *Dendra2-cal1*, *cenp-C*-*Dendra2* knock-in lines, *CID-GFP*, *α-tubulin-GFP*, and *UASp-FRT-H3-mCherry – PolyA-FRT-H3-eGFP* transgenic lines, respectively. No antibody was added to enhance Dendra2, GFP or mCherry signals for quantification.

The fixed immunostaining images used fluorescence signal of Dendra2 (CID, CAL1, and CENP-C) or antibodies recognizing endogenous CID or CENP-C. The 3D quantification of the fluorescence signal was done manually. Un-deconvolved raw images as 2D Z stacks were saved as un-scaled 16-bit TIF images, and the sum of the gray values of pixels in the image (“RawIntDen”) was determined using Fiji (ImageJ). A circle was drawn to include all fluorescence signal (marked by Dendra2, GFP or mCherry), and an identical circle was drawn in the hub region as the background. The gray values of the fluorescence signal pixels for each Z stack (<u>F</u>oreground <u>s</u>ignal, Fs) were calculated by subtracting the gray values of the background signal pixels (<u>B</u>ackground <u>s</u>ignal, Bs) from the gray values of the raw signal pixels (<u>R</u>aw <u>s</u>ignal, Rs). The total amount of the fluorescence signal in the nuclei was calculated by adding the gray values of the fluorescence signal from all Z stacks. The total amount of the fluorescence signal (Fs) in the nuclei with Z stacks (Z1+…+Zn): Fs (Z1+…+Zn) = [(Rs-Bs)1+…+(Rs-Bs)n]. All quantification of fluorescence signal was done using this method.

#### Define different categories of asymmetric

To define different categories (highly asymmetric, medium asymmetric, and symmetric) for sister centromeres in prometaphase, we used those ratios in symmetrically dividing SGs (SG1/SG2) to define the symmetric range as defined previously^19^. For example, in prometaphase, ratios above (mean + SE = ∼1.2) are called ‘asymmetric’ and below are called ‘symmetric’. Among the asymmetric group, we further classified them into two categories, medium asymmetric (between 1.2- to 1.4-fold difference) and highly asymmetric (> 1.4-fold difference).

To define different categories (highly asymmetric, medium asymmetric, and symmetric) for sister kinetochores in prometaphase, we used those ratios in symmetrically dividing SGs (SG1/SG2) to define the symmetric range as defined previously^19^. For example, in prometaphase, ratios above (mean + SE = ∼1.2) are called ‘asymmetric’ and below are called ‘symmetric’. Among the asymmetric group, we further classified them into two categories, medium asymmetric (between 1.2- to 1.4-fold difference) and highly asymmetric (> 1.4-fold difference).

### Statistics

Statistics analysis (paired t test, with a 95% confidence interval) was performed in Prism 6 (GraphPad). Data are presented as Average ± SE and significant difference between two groups were noted by asterisks (^∗∗∗∗^ p < 10^−4^). Correlation between the centromere and the kinetochore pairs were analyzed using Pearson correlation method in Prism 6.

## Data and Code Availability

The published article includes all datasets generated or analyzed during this study. Original data for Supplemental movies and tables in the paper is deposited to Mendeley Data and available at:

## Acknowledgments

We thank Y. Yamashita, S. Erhardt, M. Van Doren, and X.C. lab members for insightful suggestions. We thank S. Erhardt for anti-CID and anti-CENP-C, and Johns Hopkins Integrated Imaging Center for confocal imaging. This work was supported by the Howard Hughes Medical Institute, the National Institutes of Health, NIGMS, MIRA 2R35GM127075 (X.C.) and Johns Hopkins University Training Grant: T32GM144272 (H.S.H).

## Author Contributions

R.R. and X.C. conceptualized the study. R.R., H.S.H and M.P. performed all the experiments and data analysis. R.R. and X.C. wrote the manuscript.

