## Supplemental Information for "A Tunable Centromere-inheritance Switch Links DNA Replication to Germline Regeneration and Reproductive Aging"

### Supplementary Information

#### Supplementary Figures and Supplementary Figure Legends:

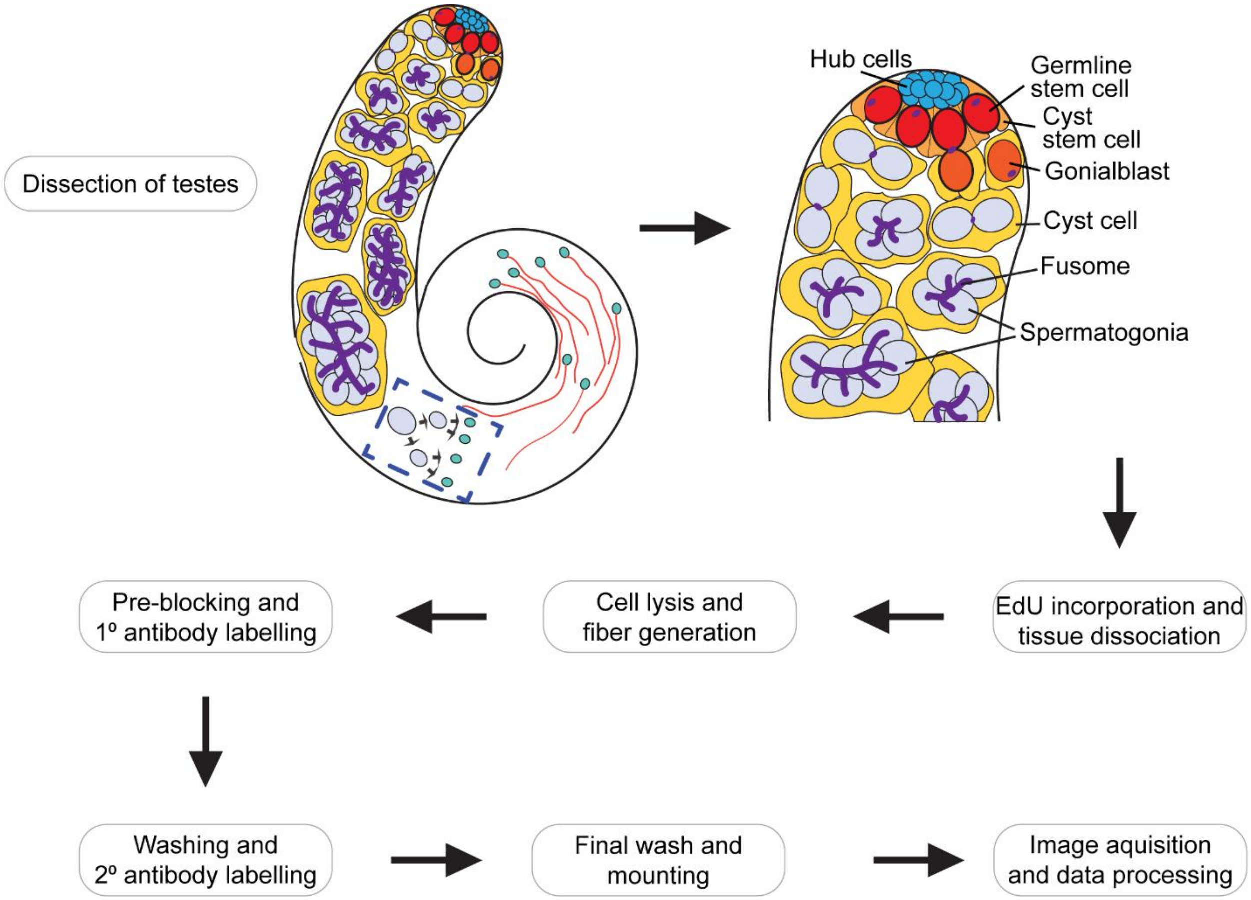

**Figure S1: Experimental workflow for chromatin fiber preparation to investigate protein distribution during DNA replication.**

Schematic illustration of the experimental workflow for isolating and preparing single-molecule chromatin fibers from *Drosophila* male germ cells. The chromatin fiber assay enables high-resolution visualization and analysis of protein distribution between the two replicative DNA strands, facilitating investigation of the replication-associated distribution of centromeric proteins[42].

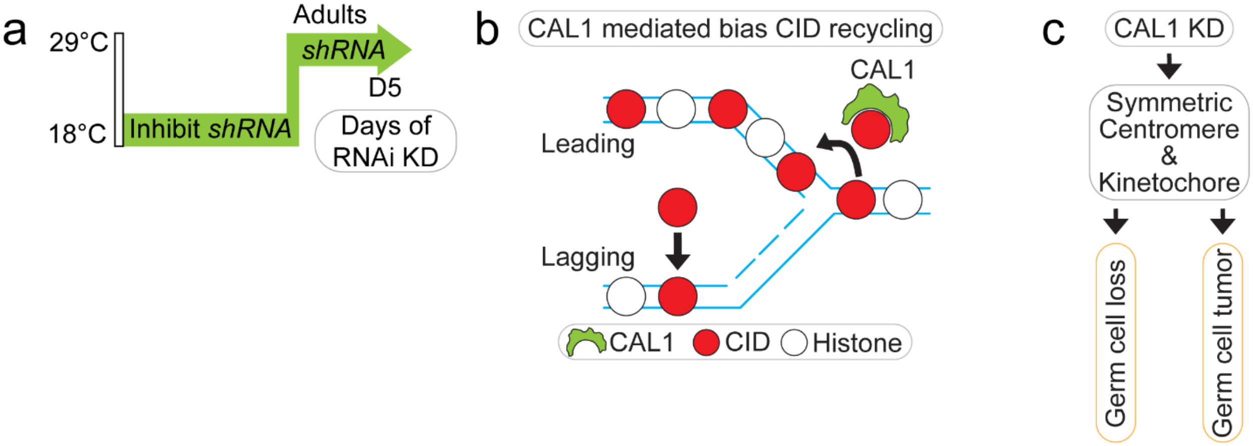

**Figure S2: Temporal regulation of CAL1 knockdown and proposed roles of CAL1 in replication-coupled CID incorporation and male germline homeostasis.**

**a,** Schematic illustration of the temperature-sensitive regime used to knockdown (KD) *cal1* temporally in adult *Drosophila* male germ cells. Temperature shifts control the induction of*cal1*-targeting short hairpin RNA (shRNA), allowing knocking down *cal1* specifically during adulthood while minimizing potential developmental effects. The knockdown was for 5 days before subsequent analysis. **b,** Proposed model illustrating the potential role of CAL1 in replication-coupled recycling of pre-existing CID. During S-phase, CAL1 facilitate the preferential re-incorporation of parental CID onto the leading DNA strand, thereby contributing to asymmetric centromeric CID distribution between sister chromatids. **c,** Proposed model illustrating the requirement for CAL1 in maintaining germline homeostasis and coordinating proper differentiation of the *Drosophila* male germline. Knockdown of *cal1* disrupts germline homeostasis, resulting in several distinct phenotypes, including germ cell loss and tumor-like accumulation of undifferentiated germ cells, highlighting the importance of CAL1 in regulating germ cell maintenance and differentiation.

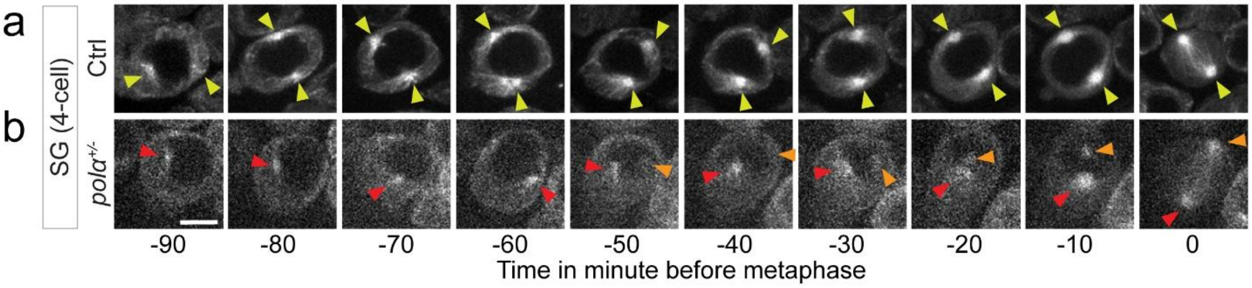

**Figure S3: Reduced Polα induces temporal asymmetry in centrosomal microtubule activity in spermatogonia.**

**a,b,** Representative time-lapse montages of spermatogonia (4-cell SGs) from 4-weeks old control (**a**) and whole-animal $pol\alpha50^{+/-}$ (**b**) *Drosophila* testes expressing α-tubulin–GFP under *nanos*-Gal4 driver. Metaphase was designated as time 0, with preceding time points indicated in negative minutes. In control SGs (**a**), both centrosomes exhibited nearly simultaneous microtubule nucleation activity during late G2, maintaining comparable activity (yellow arrow heads) as cells progressed into mitosis. In contrast, $pol\alpha50^{+/-}$ SGs (**b**) exhibited pronounced temporal asymmetry, with one centrosome initiating robust microtubule activity approximately 90 minutes (red arrow heads) before metaphase, preceding activation of the second centrosome at the G2/M transition (~ -50 min, orange arrow head). Scale bars=5 µm.

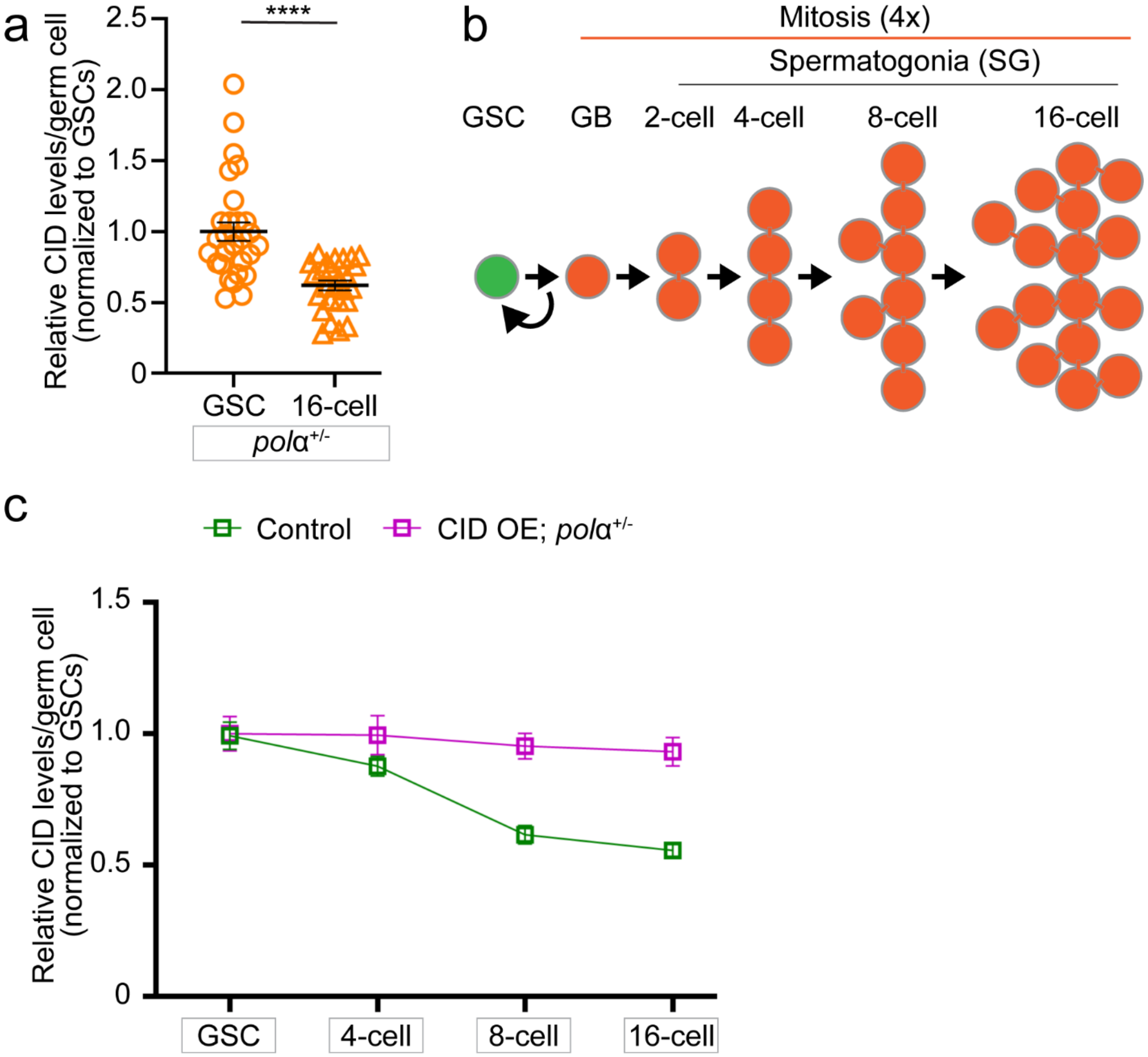

**Figure S4: CID overexpression counteracts the progressive decline in centromeric CID levels during male germline differentiation in Polα-reduced testes.**

**a,** Quantification of centromeric CID fluorescence intensity (normalized to GSC fluorescence mean intensity) in GSCs and 16-cell SG cysts from $pol\alpha50^{-/+}$ testes. Data showing a significant decline in centromeric CID fluorescence between GSC=$1 \pm 0.07$ (n=29), and 16-cell=$0.62 \pm 0.03$ (n=26)], Statistical analysis was done using unpaired t test: $P<10^{-4}$ (****). **b,** Schematic illustration of GSC division and progressive differentiation in the *Drosophila* male germline. GSC residing adjacent to the hub undergo asymmetric division to produce a self-renewing GSC and a differentiating gonialblast, which subsequently undergoes transit-amplifying divisions to generate

2-, 4-, 8- and 16-cell SG cysts before entering into meiosis. **c,** Line graph showing the relative centromeric CID fluorescence intensity in GSCs and 4-, 8- and 16-cell SGs from control and CID-overexpressing $pol\alpha50^{+/-}$ testes. Control germ cells exhibit a progressive reduction in centromeric CID fluorescence during differentiation, whereas CID overexpression in the *polα50* heterozygous background rescue this decline, maintaining centromeric CID levels in differentiating SGs. These findings indicate that increased CID expression counteracts the differentiation-associated reduction in centromeric CID abundance in the Polα-reduced background. Statistical analysis was done using Two-Way ANOVA, for differentiation factor: $P < 10^{-4}$ (****), for genotype factor: $P < 10^{-4}$ (****), and for interaction: $P < 0.0012$ (**).

#### Supplementary Movies:

##### Movie S1: Synchronous onset of centrosomal microtubule nucleation in a wild-type spermatogonium (related to Fig. 5c).

Live imaging of α-tubulin–GFP in a wild-type *Drosophila* spermatogonium (SG) from mid-G2 to metaphase. Neither centrosome shows detectable microtubule nucleation during mid-G2 (-150min). Both centrosomes begin nucleating microtubules about the same time at the late G2-to-mitosis transition, approximately 90 min before metaphase (yellow arrowhead). Each frame is a three-dimensional reconstruction of approximately 10 optical sections acquired at 1-µm spacing. Image stacks were collected every 10 min for 10–15 h. Metaphase defines 0 min, and negative values indicate minutes before metaphase. Quantification is shown in Fig. 5c. Scale bar=5 µm.

##### Movie S2: A Polα-heterozygous spermatogonium exhibits germline stem cell-like asymmetry in the timing of centrosomal microtubule nucleation (related to Fig. 5d).

Live imaging of α-tubulin–GFP in a Polα-heterozygous *Drosophila* SG from mid-G2 to G1. One centrosome (red arrow) starts nucleating microtubules in mid-G2, 150 min before metaphase. The second centrosome (orange arrow) begins nucleating microtubules approximately 50 min before metaphase, at the late G2-to-mitosis transition. The earlier-active centrosome maintains higher microtubule activity until prometaphase. By metaphase, activity is comparable at the two centrosomes. This temporal asymmetry resembles that observed in wild-type germline stem cells

(GSCs)[19]. Each frame is a three-dimensional reconstruction of approximately 12 optical sections acquired at 1-µm spacing. Image stacks were collected every 10 min for 10–15 h. Metaphase defines 0 min, and negative values indicate minutes before metaphase. Quantification is shown in Fig. 5d. Scale bar, 5 µm.

**Movie S3: Germ cells retain their apical organization during mitosis in a 4-week-old Polα-heterozygous testis (related to Fig. 5).**

Live imaging of α-tubulin–GFP in a testis from a 4-week-old Polα-heterozygous *Drosophila* male. Mitotic cells include a GSC (red outline, 240 min), a GB (blue outline, 120 min) and 4-cell (yellow outline, 180 min) and 8-cell (yellow outline, 230 min) spermatogonial cysts. Germ cells remain closely associated with the testis apex as they divide, consistent with maintenance of tissue organization at young age. Each frame is a three-dimensional reconstruction of approximately 20 optical sections acquired at 1-µm spacing. Time is shown in minutes from the first frame. Scale bar, 25 µm.

**Movie S4: Germ cells remain mitotically active but are disorganized at the apex of a 4-week-old wild-type testis (related to Fig. 5).**

Live imaging of α-tubulin–GFP in a testis from a 4-week-old wild-type *Drosophila* male. Mitotic cells include a GB (blue outline, 0 min) and 4-cell (yellow outline, 100 min) and 8-cell (orange outline, 150 min) spermatogonial cysts, as well as a 2-cell spermatogonial cyst (magenta outline, 290). Germ cells are loosely arranged at in the testis. The 2-cell cyst outlined in magenta drifts away from the apex after mitosis, illustrating the loss of germ-cell organization despite continued division. Each frame is a three-dimensional reconstruction of approximately 20 optical sections acquired at 1-µm spacing. Time is shown in minutes from the first frame. Scale bar, 25 µm.

#### Supplementary Tables:

**Table S1: Quantification of CID ratios between newly replicated sister centromeres.** Quantification of centromeric CID (the *Drosophila* CENP-A homologue) fluorescence intensity on newly replicated sister chromatin fibers isolated from early-stage male germ cells. Chromatin fibers were imaged using Stimulated Emission Depletion (STED) super-resolution microscopy to resolve newly replicated sister chromatids. This table provides measurements of CID fluorescence intensity and the corresponding sister-centromere intensity ratios, enabling assessment of asymmetric CID distribution during S phase.

| # | **CID ratio** |
| --- | --- |
| 1 | 2.04 |
| 2 | 1.69 |
| 3 | 1.55 |
| 4 | 1.59 |
| 5 | 1.80 |
| 6 | 2.65 |
| 7 | 1.98 |
| 8 | 1.56 |
| 9 | 1.38 |
| 10 | 2.93 |
| 11 | 1.54 |
| 12 | 1.90 |
| 13 | 2.50 |
| 14 | 1.09 |
| 15 | 1.32 |
| 16 | 3.02 |
| 17 | 1.73 |
| 18 | 2.88 |
| 19 | 1.08 |

**Table S2: Simultaneous quantification and correlation analysis of CID and CENP-C asymmetry on newly replicated sister centromeres.** Quantification of CID and CENP-C fluorescence intensity on the same newly replicated sister chromatin fibers isolated from early-stage male germ cells and imaged using STED super-resolution microscopy. The table provides sister-centromere fluorescence intensity ratios for CID and CENP-C simultaneously, with paired measurements used to assess their correlation. These analyses examine the relationship between replication-associated CID and CENP-C asymmetry and their coordinated distribution between newly replicated sister centromeres.

| # | **CID** | **CENP-C** |
| --- | --- | --- |
| 1 | 2.04 | 1.93 |
| 2 | 1.69 | 2.66 |
| 3 | 1.55 | 2.87 |
| 4 | 1.59 | 1.57 |
| 5 | 1.09 | 1.24 |
| 6 | 1.80 | 1.73 |
| 7 | 1.56 | 1.58 |
| 8 | 1.90 | 1.60 |
| 9 | 2.65 | 3.02 |
| 10 | 2.93 | 3.10 |
| 11 | 1.98 | 2.48 |
| 12 | 1.38 | 1.63 |
| 13 | 2.50 | 2.07 |
| 14 | 1.54 | 1.59 |
| 15 | 1.32 | 1.44 |

**Table S3: Quantification of cell-type- and stage-specific CID asymmetry on newly replicated sister centromeres.** Quantification of centromeric CID fluorescence intensity ratios between newly replicated sister chromatids in GSCs and differentiating SGs. Chromatin fibers were isolated from germ cells using the GSC-specific *nanos*-Gal4; *bam*-Gal80 driver or the SG-specific *bam*-Gal4 driver. Sister-centromere CID fluorescence intensity ratios were quantified to compare replication-associated asymmetric CID distribution between GSCs and SGs.

| # | **GSC** | **SG** |
| --- | --- | --- |
| 1 | 1.63 | 1.36 |
| 2 | 1.98 | 1.37 |
| 3 | 1.58 | 1.09 |
| 4 | 1.50 | 1.11 |
| 5 | 2.58 | 1.03 |
| 6 | 2.58 | 1.01 |
| 7 | 1.61 | 1.40 |
| 8 | 2.49 | 1.34 |
| 9 | 2.10 | 1.30 |
| 10 | 1.69 | 1.08 |
| 11 | 1.62 | 1.02 |
| 12 | 1.61 | 1.07 |
| 13 | 1.79 | 1.12 |
| 14 | 2.67 | 1.17 |
| 15 | 1.99 | 1.41 |
| 16 | 1.59 | 1.42 |
| 17 | 2.95 | 1.46 |
| 18 | 1.55 | 1.58 |
| 19 | 1.91 | 1.67 |
| 20 | 2.50 | 1.71 |
| 21 | 2.24 | 1.80 |

**Table S4: Quantification of CAL1 ratios between newly replicated sister centromeres.** Quantification of centromeric CAL1 fluorescence intensity on newly replicated sister chromatin fibers isolated from early-stage male germ cells. Chromatin fibers were imaged using STED super-resolution microscopy to resolve sister chromatids. The table provides CAL1 fluorescence intensity measurements and the corresponding sister-centromere intensity ratios, enabling assessment of asymmetric CAL1 distribution during replication-.

| # | **CAL1 Ratio** |
| --- | --- |
| 1 | 1.02 |
| 2 | 1.09 |
| 3 | 1.51 |
| 4 | 1.42 |
| 5 | 1.65 |
| 6 | 1.95 |
| 7 | 2.02 |
| 8 | 2.53 |

**Table S5: Quantification of replication-associated CID and CENP-C asymmetry following CAL1 knockdown.** Quantification of CENP-C fluorescence intensity ratios between newly replicated sister centromeres following 5 days of CAL1 knockdown (KD) in adult male germ cells. Chromatin fibers were isolated from CAL1-KD testes and visualized using STED super-resolution microscopy to resolve newly replicated sister chromatids. The table provides CENP-C sister-centromere intensity ratios in control (from Supplementary Table 2) and CAL1 KD testes to assess the effects of CAL1 depletion on replication-associated asymmetric centromeric protein distribution.

| # | **Control** | **CAL1 KD** |
| --- | --- | --- |
| 1 | 1.93 | 1.42 |
| 2 | 2.66 | 1.29 |
| 3 | 2.87 | 1.23 |
| 4 | 1.57 | 1.1 |
| 5 | 1.24 | 1.06 |
| 6 | 1.73 | 1.05 |
| 7 | 1.58 | |
| 8 | 1.60 | |
| 9 | 2.99 | |

| | |
|---|---|
| 10 | 2.97 |
| 11 | 2.48 |
| 12 | 1.63 |
| 13 | 2.07 |
| 14 | 1.59 |
| 15 | 1.44 |

**Table S6: Quantification of germline stem cell maintenance following temporal CAL1 knockdown.** Quantification of GSC numbers in *Drosophila* male testes following temporally controlled CAL1 KD in the germline. GSC numbers were assessed at days 0, 2, 3 and 5 of RNA interference (RNAi) induction: in control testes expressing mCherry-targeting RNAi (control KD) *versus* in testes expressing CAL1 RNAi (CAL1 KD). The table provides GSC counts at each time point to evaluate the effects of progressive CAL1 knockdown on GSC maintenance and germline homeostasis.

| # GSC | CAL1 KD(D0) | mCherry KD (D2) | CAL KD (D2) | mCherry KD (D3) | CAL1 KD (D3) | mCherry KD (D5) | CAL1 KD (D5) |
|---|---|---|---|---|---|---|---|
| 1 | 10 | 8 | 11 | 6 | 5 | 7 | 0 |
| 2 | 14 | 12 | 9 | 8 | 1 | 9 | 0 |
| 3 | 12 | 15 | 7 | 7 | 6 | 7 | 0 |
| 4 | 9 | 8 | 12 | 10 | 9 | 8 | 0 |
| 5 | 9 | 8 | 10 | 7 | 0 | 5 | 0 |
| 6 | 9 | 6 | 12 | 12 | 11 | 5 | 0 |
| 7 | 12 | 8 | 11 | 9 | 3 | 11 | 0 |
| 8 | 10 | 7 | 8 | 8 | 9 | 12 | 0 |
| 9 | 8 | 9 | 6 | 7 | 5 | 8 | 0 |
| 10 | | 10 | 12 | 8 | 2 | 10 | 0 |
| 11 | | 6 | 10 | 8 | 3 | 9 | 0 |
| 12 | | 6 | 18 | 8 | 5 | 8 | 0 |

| | | | | | | | |
|---|---|---|---|---|---|---|---|
| 13 | | 6 | | 9 | 1 | 10 | 0 |
| 14 | | 10 | | 7 | 4 | 7 | 0 |
| 15 | | 6 | | 10 | 2 | 6 | 0 |
| 16 | | 6 | | 6 | 3 | 7 | 0 |
| 17 | | | | 7 | 4 | 8 | 0 |
| 18 | | | | 7 | 3 | 9 | 0 |
| 19 | | | | 11 | 3 | 6 | 0 |
| 20 | | | | 9 | 5 | 6 | 0 |
| 21 | | | | 10 | 1 | 7 | 0 |
| 22 | | | | 9 | 0 | 8 | 0 |
| 23 | | | | | 0 | 10 | 0 |
| 24 | | | | | 0 | 6 | 0 |
| 25 | | | | | 6 | | 0 |
| 26 | | | | | 2 | | 0 |
| 27 | | | | | 2 | | 0 |
| 28 | | | | | 2 | | 0 |
| 29 | | | | | 3 | | |
| 30 | | | | | 1 | | |
| 31 | | | | | 1 | | |
| 32 | | | | | 4 | | |
| 33 | | | | | 1 | | |
| 34 | | | | | 2 | | |
| 35 | | | | | 3 | | |
| 36 | | | | | 0 | | |
| 37 | | | | | 0 | | |
| 38 | | | | | 2 | | |
| 39 | | | | | 0 | | |
| 40 | | | | | 3 | | |
| 41 | | | | | 0 | | |
| 42 | | | | | 0 | | |

| | | | | | |
|---|---|---|---|---|---|
| 43 | | | | | 7 |
| 44 | | | | | 1 |
| 45 | | | | | 4 |

**Table S7: Reduced Pol$\alpha$ dosage induces asymmetric CID distribution between sister centromeres in differentiating spermatogonia.** Quantification of CID fluorescence intensity ratios between sister centromeres in prometaphase germ cells imaged using super-resolution microscopy. Sister-centromere CID asymmetry was assessed in control GSCs, control SGs and $pol\alpha50^{+/-}$ SGs. Whereas control SGs exhibit a more symmetric sister-centromere CID distribution than GSCs, reduced Pol$\alpha$50 induces increased CID asymmetry in SGs, resembling the asymmetric sister-centromere distribution observed in control GSCs.

| # | GSC | SG | |
|---|---|---|---|
| | $pol\alpha50^{+/-}$ | **Ctrl** | $pol\alpha50^{+/-}$ |
| 1 | 1.10 | 1.01 | 1.29 |
| 2 | 1.67 | 1.39 | 1.34 |
| 3 | 1.70 | 1.43 | 1.46 |
| 4 | 2.28 | 1.05 | 1.31 |
| 5 | 1.25 | 1.06 | 1.64 |
| 6 | 1.43 | 1.01 | 1.35 |
| 7 | 1.54 | 1.31 | 1.05 |
| 8 | 1.82 | 1.19 | 1.39 |
| 9 | 1.05 | 1.15 | 1.05 |
| 10 | 1.22 | 1.02 | 1.90 |
| 11 | 1.37 | 1.07 | 2.10 |
| 12 | 1.18 | 1.27 | 1.29 |
| 13 | 1.15 | 1.14 | 1.01 |
| 14 | 1.68 | 1.09 | 1.21 |
| 15 | 1.55 | 1.11 | 1.51 |

| | | | |
|---|---|---|---|
| 16 | 1.28 | 1.14 | 1.13 |
| 17 | 1.80 | 1.17 | 1.22 |
| 18 | 1.96 | 1.03 | 1.28 |
| 19 | 1.46 | 1.10 | 1.25 |
| 20 | 1.34 | 1.13 | 1.13 |
| 21 | 1.52 | 1.15 | 1.53 |
| 22 | 2.39 | 1.07 | 1.69 |
| 23 | 1.88 | 1.23 | 1.33 |
| 24 | 1.41 | 1.26 | 1.64 |
| 25 | 1.18 | 1.12 | 1.28 |
| 26 | 1.38 | 1.25 | 1.20 |
| 27 | 1.70 | 1.10 | 1.07 |
| 28 | 1.53 | 1.03 | 2.15 |
| 29 | 1.69 | 1.20 | 1.98 |
| 30 | 1.93 | 1.08 | |
| 31 | 1.57 | 1.19 | |
| 32 | 2.02 | 1.10 | |
| 33 | 1.52 | 1.18 | |
| 34 | 1.76 | 1.14 | |
| 35 | 1.21 | 1.16 | |
| 36 | 1.58 | | |
| 37 | 1.65 | | |

**Table S8: Reduced Pol*α* dosage promotes asymmetric CID distribution on newly replicated sister centromeres in spermatogonia.** Quantification of CID fluorescence intensity ratios between newly replicated sister chromatids in control and $pol\alpha 50^{+/-}$ SGs. Chromatin fibers were isolated from germ cells using the SG-specific *bam*-Gal4 driver and analyzed. The table provides CID sister-centromere fluorescence intensity ratios in control and $pol\alpha 50^{+/-}$ SGs to evaluate the effect of reduced Polα dosage on CID distribution during DNA replication in differentiating germ cells.

| # | **SG** | |
| --- | --- | --- |
| | **Control** | ***polα*50**$^{+/-}$ |
| 1 | 1.36 | 1.64 |
| 2 | 1.37 | 1.99 |
| 3 | 1.09 | 1.60 |
| 4 | 1.11 | 1.50 |
| 5 | 1.03 | 2.59 |
| 6 | 1.01 | 2.59 |
| 7 | 1.40 | |
| 8 | 1.34 | |
| 9 | 1.30 | |
| 10 | 1.08 | |
| 11 | 1.02 | |
| 12 | 1.07 | |
| 13 | 1.12 | |
| 14 | 1.17 | |
| 15 | 1.41 | |
| 16 | 1.42 | |
| 17 | 1.46 | |
| 18 | 1.58 | |
| 19 | 1.67 | |
| 20 | 1.71 | |
| 21 | 1.80 | |

**Table S9: Quantification of temporal asymmetry of microtubule dynamics in control and Polα50-reduced spermatogonia.** Quantification of relative microtubule abundance (%)

associated with the two centrosomes in 4-cell SG from 4-week-old control and $pol\alpha50^{+/-}$ males. Microtubule dynamics were monitored by live-cell imaging and quantified during the intervals preceding metaphase. The centrosome exhibiting greater microtubule activity was designated the high-microtubule-activity centrosome (high MTs, green), whereas its counterpart was designated the low-microtubule-activity centrosome (low MTs, red). The table provides relative measurements from both centrosomes to assess temporal differences in microtubule organization between control and $pol\alpha50^{+/-}$ SGs.

| | Control | | $pol\alpha50^{+/-}$ | |
| --- | --- | --- | --- | --- |
| Time (in min) | High MTs | Low MTs | High MTs | Low MTs |
| -70 | 61.51 | 38.49 | 78.84 | 21.16 |
| -60 | 54.58 | 45.42 | 77.54 | 22.46 |
| -50 | 52.41 | 47.59 | 74.96 | 25.04 |
| -40 | 51.02 | 48.98 | 74.27 | 25.73 |
| -30 | 50.90 | 49.10 | 68.71 | 31.29 |
| -20 | 49.56 | 50.44 | 62.62 | 37.38 |
| -10 | 48.81 | 51.19 | 50.05 | 49.95 |
| 0 | 49.14 | 50.86 | 46.67 | 53.33 |

**Table S10: Quantification of nuclear CID abundance during male germline differentiation.** Quantification of nuclear CID fluorescence intensity in GSCs and differentiating 4-, 8- and 16-cell SGs in the *Drosophila* male germline. The table provides measurements of CID signals per nucleus across successive stages of germline differentiation, enabling assessment of changes in centromeric CID levels during germ cell differentiation.

| | Control (**yw/OR**) | | | | $pol\alpha50^{+/-}$ | | | |
| --- | --- | --- | --- | --- | --- | --- | --- | --- |
| # | GSC | 4-cell | 8-cell | 16-cell | GSC | 4-Cell | 8-Cell | 16-Cell |
| 1 | 1.14 | 1.19 | 0.57 | 0.34 | 1.10 | 1.66 | 1.43 | 1.36 |
| 2 | 0.66 | 0.90 | 0.64 | 0.48 | 1.07 | 1.78 | 1.04 | 1.26 |
| 3 | 1.32 | 0.84 | 0.58 | 0.44 | 1.08 | 1.54 | 1.31 | 1.13 |

| | | | | | | | | |
|---|---|---|---|---|---|---|---|---|
| 4 | 0.89 | 1.31 | 0.53 | 0.58 | 0.97 | 1.10 | 1.27 | 1.02 |
| 5 | 1.16 | 1.04 | 0.75 | 0.67 | 1.22 | 0.70 | 1.15 | 1.37 |
| 6 | 1.00 | 0.81 | 0.58 | 0.44 | 1.04 | 0.57 | 1.15 | 1.43 |
| 7 | 0.92 | 0.84 | 0.67 | 0.53 | 0.67 | 0.66 | 1.07 | 0.95 |
| 8 | 0.92 | 0.88 | 0.91 | 0.61 | 0.59 | 0.61 | 1.03 | 0.91 |
| 9 | 0.95 | 1.00 | 0.42 | 0.64 | 0.51 | 0.79 | 1.23 | 0.75 |
| 10 | 1.07 | 0.91 | 0.40 | 0.64 | 0.45 | 0.67 | 0.73 | 0.95 |
| 11 | 1.04 | 0.82 | 0.43 | 0.37 | 0.49 | 0.66 | 0.83 | 0.65 |
| 12 | 0.86 | 1.18 | 0.61 | 0.53 | 1.58 | 0.57 | 0.90 | 0.71 |
| 13 | 0.94 | 1.01 | 0.52 | 0.48 | 1.60 | 1.42 | 0.61 | 0.69 |
| 14 | 1.18 | 0.92 | 0.57 | 0.41 | 1.65 | 1.13 | 0.67 | 0.30 |
| 15 | 0.61 | 0.72 | 0.67 | 0.43 | 1.03 | 0.72 | 0.57 | 0.73 |
| 16 | 0.72 | 0.53 | 0.59 | 0.44 | 0.80 | 0.80 | 0.85 | 0.78 |
| 17 | 0.92 | 0.78 | 0.58 | 0.66 | 0.95 | | 0.43 | 0.76 |
| 18 | 1.61 | 1.02 | 0.52 | 0.74 | 0.91 | 0.95 | 1.15 | 0.85 |
| 19 | 0.76 | 1.21 | 0.55 | 0.66 | 0.94 | 0.99 | 1.14 | 0.80 |
| 20 | 1.17 | 0.60 | 0.71 | 0.68 | 1.12 | 1.27 | 1.40 | 0.72 |
| 21 | 1.17 | 0.69 | 0.63 | 0.61 | 1.02 | 1.19 | 1.05 | 0.84 |
| 22 | | 0.61 | 1.14 | 0.64 | 1.26 | 1.25 | 1.04 | 0.80 |
| 23 | | 0.56 | 0.54 | | 0.93 | 0.89 | 1.13 | 1.07 |
| 24 | | 0.71 | | | 1.05 | 0.94 | 0.77 | 1.28 |
| 25 | | 0.79 | | | | | 0.73 | 1.21 |
| 26 | | 0.82 | | | | | 0.70 | |
| 27 | | 0.91 | | | | | 0.67 | |
| 28 | | 1.14 | | | | | 0.76 | |
| 29 | | 0.99 | | | | | 0.79 | |

**Table S11: Analysis of male fertility during aging in control, Polα-reduced and CID-overexpressing flies.** Quantification of male fertility in control, $pol\alpha50^{+/-}$ and CID-OE; $pol\alpha50^{+/-}$

*Drosophila* males during aging. Fertility was assessed at weekly intervals from day 7 to day 56 (D7, D14, D21, D28, D35, D42, D49 and D56) using the assay described in Methods. The number for control [D7 (n=5), D14 (n=18), D21 (n=12), D28 (n=20), D35 (n=11), D42 (n=18), D49 (n=12) and D56 (n=11)], $pol\alpha50^{+/-}$ [D7 (n=17), D14 (n=17), D21 (n=16), D28 (n=25), D35 (n=13), D42 (n=21), D49 (n=20) and D56 (n=19)] and CID-OE; $pol\alpha50^{+/-}$ [D7 (n=12), D14 (n=21), D21 (n=20), D28 (n=23), D35 (n=15), D42 (n=9), D49 (n=10) and D56 (n=11)]. The table provides the number of hatched progenies at each age and genotype, enabling comparison of age-associated changes in reproductive output and the combined effects of reduced Polα dosage and CID overexpression on male fertility.

| **Days (D)** | **yw/OR** | $pol\alpha50^{+/-}$ | **CID;** $pol\alpha50^{+/-}$ |
| --- | --- | --- | --- |
| D7 | 165.60 | 175.65 | 188.58 |
| D14 | 176.67 | 192.44 | 188.33 |
| D21 | 170.42 | 174.38 | 175.05 |
| D28 | 122.30 | 179.12 | 178.04 |
| D35 | 117.27 | 176.92 | 177.80 |
| D42 | 80.88 | 168.95 | 185.78 |
| D49 | 47.50 | 138.90 | 175.30 |
| D56 | 28.09 | 111.00 | 143.00 |
